# Modality choice shapes biological information recovery in plant single-cell and single-nucleus transcriptomics

**DOI:** 10.64898/2026.12.23.776398

**Authors:** Kelvin Adema, Sophia Muller, Amber van Seters, Rens Holmer, Wouter Kohlen

## Abstract

Single-cell and single-nucleus RNA sequencing provide researchers with access to cellular heterogeneity, but sample distinct RNA compartments, which has non-trivial consequences for the recovered biology. Here, we systematically compare matched protoplast and nuclear transcriptomes from the *Medicago truncatula* root susceptible zone following mock treatment, exposure to rhizobial symbiotic signals (Nod factors) or cytokinin, complemented with published *Arabidopsis thaliana* root tip datasets. Neither dissociation method was transcriptionally neutral. Both induced a shared preparation-associated stress response, though the protoplasting response was broader. Nuclear samples were also less consistent and converted fewer reads into informative unique molecular identifiers. Despite these technical differences, both modalities recovered cell identity and response programme directionality. However, the individual gene composition and effect size were modality dependent. Protoplasts and nuclei thus do not offer interchangeable views of gene expression. They differ in preparation reliability, molecular recovery and gene-level representations of biology. Modality choice should therefore be guided by the biological property of interest, rather than by treating either modality as yielding a superior representation of the transcriptome: protoplasts where digestion is reliable and per-cell molecular yield matters, nuclei for recalcitrant tissues and fast, transient responses.

## Introduction

Plants are complex multicellular organisms composed of diverse and highly specialized cell types that are spatially organised into tissues and organs. Although these cells share the same genome, each individual cell adopts a distinct transcriptional programme, reflecting its unique identity, function and developmental trajectory (Birnbaum et al., 2003; Brady et al., 2007). Dissecting this cellular heterogeneity has long been a central challenge in plant biology. Bulk RNA sequencing approaches average gene expression across large populations of cells, masking cell-type-specific signals and obscuring rare or transient cell states (Kolodziejczyk et al., 2015; Rich-Griffin et al., 2020).

The advent of single-cell RNA sequencing (scRNA-seq) has revolutionized our ability to address cellular heterogeneity. High-throughput droplet- and microwell-based platforms in particular enabled the transcriptional profiling of thousands of individual cells in a single experiment at a scale and throughput previously unattainable (Klein et al., 2015; Macosko et al., 2015; G. X. Y. Zheng et al., 2017). In plants, the first successful applications of scRNA-seq were reported in 2019, when multiple studies independently generated droplet-based single-cell transcriptomes of the *Arabidopsis thaliana* (hereafter *Arabidopsis*) primary root (Denyer et al., 2019; Jean-Baptiste et al., 2019; Ryu et al., 2019; Shulse et al., 2019; T.-Q. Zhang et al., 2019). These studies demonstrated the ability to recover known cell types, identify rare populations and reconstruct developmental trajectories from a single experiment, thereby establishing the feasibility of scRNA-seq approaches in plants. In more recent years, the approach has been extended to a wide range of tissues including (lateral)roots, leaves, shoot apices, inflorescences and seeds (Gala et al., 2021; Kim et al., 2021; Picard et al., 2021; X. Xu et al., 2021; T.-Q. Zhang, Chen, & Wang, 2021), as well as to crop species such as maize, rice, tomato and soybean (Liu et al., 2023; Omary et al., 2022; Satterlee et al., 2020; T.-Q. Zhang, Chen, Liu, et al., 2021). These developments have established scRNA-seq as a crucial tool for plant biologists aiming to understand cell identity and function.

Plant single-cell sequencing efforts are increasingly coordinated through community initiatives such as the Plant Cell Atlas, which aims to generate comprehensive, high-resolution maps of plant cell types across tissues, developmental stages, and species (Plant Cell Atlas Consortium et al., 2021). As datasets continue to accumulate across different experimental conditions, it becomes increasingly important to understand how different approaches influence the captured transcriptional signal.

Despite these advances, the application of scRNA-seq in plants presents a unique technical challenge not found in mammalian systems: plant cells are enclosed within a rigid cell wall that must be removed to isolate individual cells for sequencing. This is typically achieved through enzymatic digestion of the cell wall to generate protoplasts, which can then be processed using standard single-cell workflows (Denyer et al., 2019; Grones et al., 2024). While protoplasting has been successfully applied to a range of plant tissues and species, its utility is constrained by several inherent limitations.

Protoplast isolation protocols are highly tissue- and species-specific. Cell wall composition varies substantially depending on tissue type, developmental stage and species, requiring digestion conditions to be optimised individually for each experimental system (Burton et al., 2010; Davey et al., 2005). Many tissues, particularly those with thick secondary cell walls such as lignified vascular tissues, mature stems or woody organs, are resistant to enzymatic digestion, resulting in systematic underrepresentation of certain cell types in protoplast-based datasets (Conde et al., 2021; Grones et al., 2024). Furthermore, cells located on the outer surface are more accessible to digestive enzymes than those embedded within inner tissue layers, potentially leading to spatial biases in cell type recovery (Conde et al., 2021). Together, these factors can lead to biased or incomplete representation of cell types in protoplast datasets. The nature of this bias is expected to depend heavily on the tissue and dissociation protocol, making recovery differences difficult to generalise between experimental systems.

In addition to these compositional biases, enzymatic digestion is not a transcriptionally neutral process. Dissociation-induced transcriptional artefacts are a well-documented occurrence in single-cell sequencing protocols, arising from the mechanical and enzymatic stress imposed during cell isolation (Denisenko et al., 2020; van den Brink et al., 2017). In plants, protoplasting represents a particularly severe form of this problem, as cell wall degradation exposes cells to prolonged enzymatic treatment, as well as mechanical and osmotic stress (Birnbaum et al., 2003; Denyer et al., 2019; H. Zhang et al., 2026). These responses can vary between cell types, further complicating interpretation. As a result, the observed transcriptional profile may partially reflect the dissociation process, rather than the *in vivo* cellular state, which risks confounding downstream analyses if not properly accounted for.

Despite these limitations, protoplast-based approaches remain highly informative when efficient cell isolation is feasible. By capturing intact cells together with their full cytoplasmic contents, they provide a complete representation of the mature mRNA pool, thereby enabling high-resolution identification of cell-type-specific transcriptional programmes. However, their reliance on tissue- and species-specific digestion protocols limits their general applicability; this has motivated the adoption of alternative approaches that circumvent cell wall digestion; most notably, single-nucleus RNA-sequencing (snRNA-seq).

snRNA-seq offers a compelling alternative to protoplast-based approaches by bypassing the need for cell wall digestion entirely. Rather than isolating intact cells, nuclei are released from the tissue through mechanical disruption, typically by razor blade chopping of the tissue in a detergent-based lysis buffer (Galbraith et al., 1983; Guillotin et al., 2023). Since the nuclear isolation process is comparatively rapid (minutes, rather than hours), does not require enzymatic digestion, and all steps of the isolation can be performed on ice, the transcriptional state of the nucleus is presumed to be largely preserved (Denisenko et al., 2020; Grones et al., 2024). In addition, nuclei can be isolated from frozen or fixed material, making snRNA-seq compatible with field-collected samples and long-term stored material, which offers a significant practical advantage over protoplast-based methods, which require immediate processing of fresh tissue (Grones et al., 2024; Sunaga-Franze et al., 2021). However, mechanical tissue disruption and nuclear purification are themselves perturbative procedures; avoiding protoplasting thus does not necessarily imply transcriptional neutrality. Nuclei from frozen tissue can, however, carry substantial extranuclear (ambient) RNA, so storage convenience may come at a cost in data quality (Alvarez et al., 2020; Slyper et al., 2020).

The broader tissue accessibility of snRNA-seq has driven its rapid adoption in plant biology. It has been applied to tissues recalcitrant to protoplasting, including lignified stems, root nodules and pathogen-infected tissues, as well as to a range of non-model species (Conde et al., 2021; Guillotin et al., 2023; Liu et al., 2023; Nobori et al., 2025). Early studies validated the approach by demonstrating that nuclear transcriptomes capture sufficient biological signal to recover major cell types and identity marker genes, showing general concordance with protoplast-derived datasets in well-characterised systems such as *Arabidopsis*.

However, the nuclear transcriptome is not equivalent to the cytoplasmic transcriptome captured by protoplasts. Nuclear RNA content is far lower and predominantly contains unspliced pre-mRNA and nuclear-retained transcripts rather than the mature, exported mRNA pool sampled by whole-cell approaches (Bakken et al., 2018; Grones et al., 2024; Lake et al., 2017). This fundamental difference in the captured RNA species means that the two modalities are not simply technical alternatives but may instead provide distinct and potentially complementary views of gene expression. While general concordance between protoplasts and nuclei has been reported (Farmer et al., 2021; Guillotin et al., 2023), it remains unclear whether this extends to the technical properties that determine practical utility such as preparation reliability, read utilisation, gene diversity, recovery of cell populations, ability to capture treatment-responsive signals and reliability of annotation. It is thus unclear how modality choice shapes the transcriptome data produced from the same tissue.

To address this, we performed a systematic comparison of matched single-nucleus and single-protoplast transcriptomes from the *Medicago truncatula* (hereafter *Medicago*) root susceptible zones under matched mock, Nod factor (NF) and cytokinin treatments. Nod factors are rhizobial lipochitooligosaccharide signalling molecules which, upon host plant perception, initiate a well characterised symbiotic signalling cascade. These treatments provide a biological benchmark upon which we can assess the ability of either modality to recover treatment-induced transcriptional changes. To determine the generalisability of our findings, we complemented the comparisons with published *Arabidopsis* nuclei and protoplast primary root datasets. We evaluate preparation consistency, molecular yield, biological response recovery and cell-identity discrimination. Through subsampling of input reads we further determined how modality differences translate into modality specific sequencing requirements to recover biological information. Together, these analyses aim to identify the properties unique to profiling either cellular compartment and clarify the practical trade-offs associated with profiling nuclei or intact cells.

## Experimental procedures

A graphical abstract of the experimental setup, mapping, quality control and annotation pipeline is provided in Figure 1.

**Figure 1.**
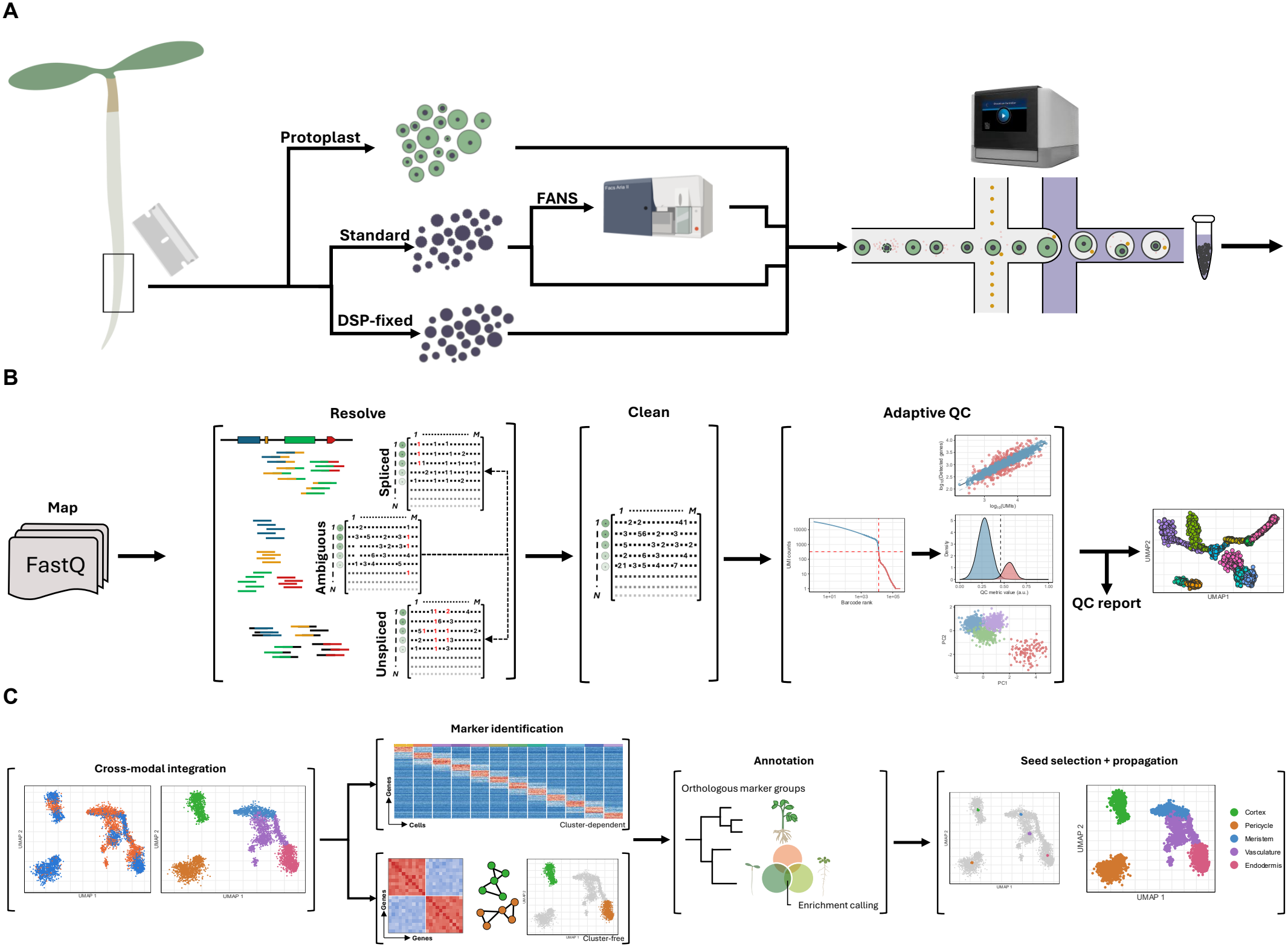
Schematic representation of the experimental and computational workflow. A) Medicago sample preparation. Susceptible zones were harvested and subjected to either nuclei or protoplasting dissociation protocols. Nuclei were additionally subjected to either fluorescence-activated nuclei sorting (FANS) or fixation with DSP. Libraries were processed using a 10x Chromium controller. B) Sample preprocessing and quality control (QC). Reads were mapped to either spliced, unspliced or ambiguous gene regions, with ambiguous reads subsequently resolved through a ratio-based assignment method. Ambient RNA was removed with CellBender. Cells were then called from barcode-rank curves and filtered with adaptive, data-driven thresholds (Adaptive QC), producing a QC report per library. C) Integration and annotation. Cross-modal samples were integrated, and identities were called using an orthology-based approach. External Arabidopsis libraries went through stages B and C.

## Plant material and growth conditions

*Medicago* seeds (wild-type Jemalong A17) were scarified by incubating them in ∼95-97% concentrated sulphuric acid for seven minutes with frequent agitation. Seeds were then rinsed six times with milli-Q water before sterilizing 10 minutes in commercial household bleach (∼4% sodium hypochlorite) and rinsed again seven times with sterilized milli-Q water. Seeds were imbibed for two hours at room temperature, before transferring them to petri-dishes containing Fahräeus (FÄ) agar (0.5 mM MgSO_4_·7H_2_O, 0.7 mM KH_2_PO_4_, 0.8 mM Na_2_HPO_4_·2H_2_O, 50 µM Fe-EDTA, 0.75 mM Ca(NO_3_)_2_, 0.7 mM CaCl_2_·2H_2_O, 1% Daishin agar and 0.1 µg per litre each of MnSO_4_, CuSO_4_, ZnSO_4_, H_3_BO_4_ and Na_2_MoO_4_) (Fåhraeus, 1957), vernalized overnight at 4°C, and germinated for 24 hours in inverted position in the dark.

To ensure uniform growth, germinated seedlings had their seedcoats removed and were transferred in groups of eight to onto filter paper overlaid in square plates containing FÄ agar. Plates were sealed with Leukopor^TM^ tape. The top edge was left open to allow for air exchange. Roots were shielded from light by wrapping bottom top half of each plate in aluminium foil. Plates were oriented vertically, and seedlings were grown for six days at 21°C with a 16:8-hour day:night cycle.

## Nod-factor and BAP applications

For nod factor (NF) and 6-benzylaminopurine (BAP) treatments, whole roots of 5-day-old seedlings were mass inoculated with either 10^-9^ M *S. meliloti 2011* Nod factors (NF), 1 µM 6-benzylaminopurine (BAP), or an equivalent concentration of DMSO (0.1%) as solvent control. The root susceptible zone (±0.5 to 1.5 cm above the root tip) was subsequently excised and subject to downstream sample preparation and sequencing.

## Single-cell and single-nucleus sample preparation and library generation Protoplast isolation

For protoplast-based libraries, 300 seedlings were germinated and grown as described above. The root susceptible zone (0.5-1.5 cm from the root tip) or the root tip (0-1 cm) was harvested and subjected to protoplast isolation as described previously (Müller et al., 2026).

## Nuclei isolation

Nuclei were isolated as described previously (Thibivilliers et al., 2020) with minor modifications. Root material was harvested and transferred to a Petri dish containing 1 mL of nuclei isolation buffer (CelLytic PN, Sigma-Aldrich, CELLTPN1) on ice. Roots were finely chopped with a razor blade for ∼five minutes, followed by incubation for 30 minutes at 4°C with mild agitation. The resulting suspension was passed through a prewetted (NIB) 20 µm cell strainer into a 15 mL collection tube. The Petri dish was rinsed twice with 500 µL NIB to maximise nuclei recovery. The filtrate was then centrifuged for 10 minutes at 1000 *x g* at 4°C. Supernatant was removed and the nuclei pellet resuspended in 300 µL PBS++ (Corning, supplemented with 0.04% w/v BSA and 0.2U/µL RNase inhibitor). Nuclei were next washed twice through centrifugation (500 *x g*, 4°C, resuspended in 300 µL and 100 µL PBS++ respectively).

Nuclei abundance and integrity were assessed through staining with propidium iodide (2 µg/ml) and imaging under a Leica fluorescence microscope. Integrity was additionally validated under a confocal microscope using Dylight488-coupled antibodies. Nuclei suspensions were subsequently processed on the 10x Genomics Chromium platform, targeting a recovery of approximately 5000 nuclei.

## DSP fixation of nuclei

Fixation-based nuclei isolation was performed as described previously (Attar et al., 2018; Thibivilliers et al., 2020) with modifications. Roots from five-day-old seedlings were transferred to 1.8 mL of Galbraith buffer (GB) (20 mM MOPS, 30 mM sodium citrate, 45 mM MgCl_2_ and 1% v/v Triton-X-100), supplemented with 3,3′-dithiobis(succinimidyl propionate) (DSP; 500 µM final concentration). Roots were incubated for 1 hour on ice before replacing the fixation buffer with 1.5 mL Tris-supplemented GB (1 mM Tris-HCl (pH = 7.0), 30 mM sodium citrate, 45 mM MgCl_2_ and 1% v/v triton-X-100). After 15 minutes of incubation under vacuum, Tris-GB was removed and replaced with 1 mL of hexylene glycol (HG, 1 M) and protease inhibitor supplemented GB. Root tissue was then finely chopped using a razor blade for approximately five minutes on ice, followed by 15 minutes of incubation at 4°C with gentle agitation.

The nuclei suspension was then filtered through sequential 40 µm and 20 µm cell strainers, each pre-wetted with HG-GB. The filtrate was washed and assessed for quality as described above. Subsequent library generation was performed according to the manufacturer’s protocols (10x Genomics, *see below*) with the addition of either 12.5 µM or 50 µM dithithreitol (DTT) to reverse the DSP-mediated crosslinking (Attar et al., 2018).

## Fluorescence-activated nuclei sorting

For fluorescence-activated nuclei sorting (FANS), nuclei were isolated using the NIB-based protocol as described above, stained with PI, and subsequently sorted using a BD FACS Aria II flow cytometer equipped with a 70 µm nozzle, 488 nm laser, and operated at 70 psi. Nuclei-enriched populations were selected from the broader event population based on forward scatter and PI fluorescence as described previously (Müller, 2026). Approximately 25,000 events were collected per sample. Following sorting, nuclei suspensions were loaded onto the 10x Genomics Chromium platform, targeting 8,000–10,000 nuclei per library.

## Sequencing library preparation

Protoplast and nuclei suspensions were loaded onto the 10x Genomics Chromium iX platform. Library generation was subsequently done using the Chromium Next GEM Single Cell 3’ V3.1 kit (CG00315) according to the manufacturer’s protocol. To improve the yield of nuclei libraries, we increased the number of PCR-amplification cycles by two.

### Published *Arabidopsis* datasets

*Arabidopsis* root tip nuclei were retrieved from <u>GSE155304</u> (Farmer et al., 2021) and protoplasts from <u>GSE123013</u> (Ryu et al., 2019). Reads were quantified against the *Arabidopsis* TAIR10 genome (Lamesch et al., 2012) with Araport 11 annotation (Cheng et al., 2017). All Ryu et al. (2019) libraries were processed according to 10xv2 chemistry. Farmer et al. (2021) described all samples as 10xv3; however, we noted the replicate 4 barcode structure to match v2 chemistry. Replicates 1 through 3 and replicate 5 were thus processed as 10xv3, while replicate 4 was processed as 10xv2. All *Arabidopsis* samples were subjected to the same mapping, quality control, and annotation pipeline as *Medicago* (described below).

## Quantification of dissociation responses

Quantification of the dissociation-induced stress response was performed through bulk RNA sequencing of intact *Medicago* root tip segments (±1,5 cm), isolated protoplasts and isolated nuclei. Plant pooling and isolation procedures for protoplasts and nuclei were identical to those described above for the single-cell experiments. Whole tissue replicates comprised 24 pooled plants from three plates of eight plants each. RNA was extracted using the E.Z.N.A. Plant RNA Kit (Omega Bio-tek, Norcross, GA, USA) according to the manufacturer’s protocol. Libraries were prepared by Novogene and sequenced on a NovaSeq 6000 with paired-end 150-base-pair reads. For *Arabidopsis*, we re-quantified two intact root and two protoplast bulk libraries from (<u>GSE123818</u>, Denyer et al., 2019).

Reads from both species were quantified with Kallisto (V0.52.0; Bray et al., 2016) using MtrunA17r5.0 with release 1.9 annotation for *Medicago* (Pecrix et al., 2018), and TAIR10 with Araport11 (Cheng et al., 2017; Lamesch et al., 2012) annotation for *Arabidopsis* respectively. Transcript counts were summed per gene and analysed using DESeq2 (V1.42.0; Love et al., 2014). Mitochondrial and plastid genes were discarded. Count matrices were prefiltered to retain genes with at least 10 counts in at least three libraries (two for *Arabidopsis*). Models were fitted separately per species, with modality method as the explanatory variable. Protoplast-versus-tissue and Medicago nuclei-versus-tissue contrasts were assessed using Wald tests and considered significant at *q* < 0.01 and |Log2FoldChange| > 1.

GO enrichment was assessed separately for induced and repressed genes using hypergeometric tests. Annotations were obtained from MtrunA17r5.0 and *org.At.tair.db* (Carlson, 2023b), respectively, and propagated to ancestor terms using *GO.db* (Carlson, 2023a). Backgrounds comprised GO-annotated genes with non-missing adjusted p-values in each species’ protoplast-versus-tissue analysis; the Medicago background was also used for nuclei. Terms containing 10–2,000 background genes were tested, with Benjamini–Hochberg correction applied separately per ontology and gene list. Reported terms contained at least five genes from the tested list, with enrichment considered significant at Benjamini-Hochberg adjusted p < 0.05.

## scRNA-seq mapping and preprocessing

Raw FASTQ files generated by Novogene (paired-end 150 bp, 30-75 Gb/sample, Illumina NovaSeq 6000 or NextSeq 2000) were mapped to the *Medicago truncatula* reference genome (Pecrix et al., 2018), V1.9 (https://medicago.toulouse.inra.fr/MtrunA17r5.0-ANR/) using alevin-fry (0.16.2; He et al., 2022) implemented via simpleaf V0.26.2 (He & Patro, 2023). We constructed a spliced + unspliced reference index using parameters --ref-type spliceu and the default intron flanking read length of 90 base pairs (--rlen 90).

For 10xv2/3 data we mapped reads using simpleaf-quant, providing the fully unfiltered 10xv2/3 whitelist and specifying the barcode geometry string “1{b[16]u[12]x:}2{r:}“ or “1{b[16]u[10]x:}2{r:}” for V3 and V2 chemistries, respectively. This geometry string specifies the first 16 bases of read one as the cellular barcode (1{b[16]}), followed by 10 (V2) or 12 (V3) bases for the UMI (u[10|12]); the remainder of the read is then discarded (x:). Read two is taken in full as the cDNA sequence (2{r:}). Mapping of external *Arabidopsis* datasets was performed identically using the TAIR10 with Araport11 genome.

## Ambiguous read resolution

Ambiguous UMI counts (*a_ij_*) mapping to either spliced or unspliced isoforms were proportionally assigned to spliced (*s_ij_*) or unspliced (*u_ij_*) based on the ratio of confidently assigned UMIs. For each gene i in cell *j* we computed a local splicing ratio:

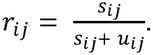

Ambiguous reads were then resolved as:

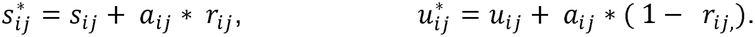

If a given gene i in cell *j* had no confidently assigned reads (*s_ij_* + *u_ij_* = 0), we computed a global, gene-level ratio:

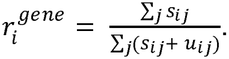

If a gene had no confidently assigned reads in any cell (∑_j_(s_ij_ + u_ij_)), we resorted to the global splicing ratio:

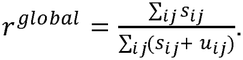

Finally, if all reads were ambiguous across the dataset (∑_ij_(s_ij_ + u_ij_) = 0), we assigned according to sample type: all reads were considered spliced for protoplast samples, or unspliced for nuclei samples. Following assignment, all reads were rounded to the nearest integer to adhere to downstream normalization and integration assumptions.

## Ambient RNA removal

The combined resolved matrix (resolved spliced + resolved unspliced) was subjected to ambient RNA removal using CellBender V0.3.2 (Fleming et al., 2023) in –remove-background mode using a learning rate of 5*10^-5^ with cuda enabled. This ambient RNA corrected count matrix was used for all downstream processing unless otherwise stated.

## Quality control metric computation

Raw and corrected count matrices were processed in Python (V3.12.13) and stored in AnnData objects, dedicating a layer to each count type (spliced, unspliced, ambiguous, resolved spliced, resolved unspliced, total raw counts and corrected counts). This layered AnnData object was subsequently used to compute a series of quality control (QC) metrics from the most relevant data source. QC metrics were computed aiming to evaluate sequencing depth, cellular complexity and sparsity, and transcript composition.

## Sequencing depth

Sequencing depth was assessed per cell using the total number of unique molecular identifiers 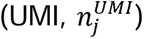 and the total number of detected genes 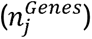. For each cell *j*:

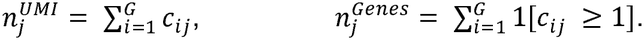

where *c_ij_* is the number of UMIs for gene i in cell j.

## Cellular complexity and sparsity

To assess the information content of each cell, we computed complexity, sparsity and Shannon entropy values. These metrics capture per-cell transcript diversity and cellular transcriptome completeness.

Cellular complexity was defined as the ratio of the number of detected genes to the number of UMIs in a cell:

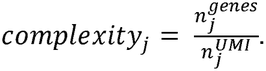

Low values indicated domination of the cell’s transcriptome by a few genes, potentially reflecting poor capture efficiency. In addition to complexity, sparsity was used to assess the ‘completeness’ of a cell’s transcriptome. On a dataset level the set of expressed genes (*E*) was first defined as the number of genes with at least 1 UMI in at least 5 cells. Sparsity was then computed as the proportion of genes absent in each cell compared to the overall number of expressed genes:

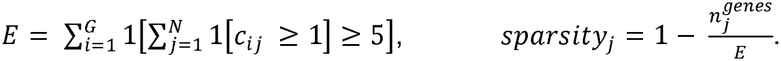

High sparsity values reflect transcriptionally relatively depleted cells, indicative of leaking, damaged or otherwise low-quality cells.

As a complementary measure of transcriptional evenness, we computed Shannon entropy on normalized expression values. UMI counts were first normalized to relative fractions (*p_ij_*) and used to compute the Shannon entropy (*H*):

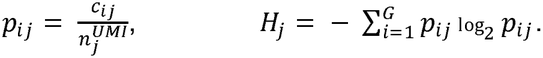

High entropy values correspond to a more uniform transcript distribution, while lower values indicate dominance by a few genes.

## Transcript composition

Metrics describing transcript compositions were calculated to identify signatures of cellular stress, organelle disruption, leakage and/or ambient RNA contamination. Mitochondrial fractions, chloroplast fractions and ribosomal RNA fractions were defined as the proportion of UMIs mapping to a given gene set of interest and computed for each cell *j* as:

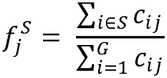

where *S* denotes the gene set of interest, *G* is the total number of genes and *c_ij_* is the UMI count of gene *i* in cell *j*. Comparatively high levels of mitochondrial and chloroplast fractions were interpreted as indicators of cell damage and leakage. In compromised cells, cytoplasmic RNA diffuses more rapidly, while organelle-derived transcripts remain relatively enriched due to their physical protection by the organelle membranes. Elevated ribosomal RNA fractions were primarily taken as indications of technical biases, such as inefficient rRNA depletion during library preparation.

## Adaptive quality control Putative droplet identification

Quality control (QC) was performed independently for each library using an automated sequential pipeline with adaptative, data driven thresholds. Putative droplets were first identified based on barcode-rank distributions. Barcode totals were sorted in descending order and log1p-transformed. Profiles were smoothed using a third-order Savitsky-Golay filter (Savitzky & Golay, 1964; Virtanen et al., 2020). Four thresholds were computed within the central 90% of ranked barcodes based on four criteria: 1) greatest absolute change in slope against log-rank, 2) the greatest perpendicular distance from the endpoint-connecting line after rescaling both axes to [0,1] (Satopää et al., 2011), 3) the maximum second derivative over successive barcode positions and 4) the minimum first derivative over successive barcode positions (Lun et al., 2019). The most lenient threshold was selected. Candidate thresholds were constrained by a lower bound of at least 500 UMIs per putative droplet and an upper bound of ten times the median UMIs per droplet. Libraries with fewer than 500 putative cells after barcode-rank filtering were considered low yield and dropped from downstream analyses.

## Adaptive thresholds

Cells passing initial barcode-rank filtering were subjected to a data-driven adaptive QC pipeline. Cells whose total UMI count, detected gene count or cellular complexity fell below three median absolute deviations (MAD) were flagged as low quality. Similarly, cells whose mitochondrial, chloroplast or ribosomal RNA fractions exceeded the median by three or more MADs were removed. UMI counts and detected gene counts were log1p-transformed prior to threshold estimation, whereas complexity and fractions were logit transformed to approximate normality. Metrics with insufficient variation (MAD = 0) were excluded from adaptive threshold computation.

In parallel, damaged cells were identified using a miQC-based probabilistic approach (Hippen et al., 2021). For mitochondrial, chloroplast and rRNA fractions independently, a two-component bivariate Gaussian Mixture Model was fitted to detected gene counts and the respective fractions. Variables were standardized (Z-scores) before fitting. Cells were classified as damaged when their posterior probability of belonging to the higher fraction component exceeded 0.75 and they exhibited elevated fractions relative to the lower-fraction population at matched gene count. This mixture-based filter was omitted when fewer than 40 cells were available, the difference in mean fractions between components was below 0.02 or the fraction had MAD zero. Mitochondrial and chloroplast genes were identified based on their gene identifier prefix (MtrunA17_MT/ATMG and MtrunA17_CP/ATCG respectively), while rRNA genes were derived from the gene biotype in the annotation file.

## Absolute thresholds

Fixed upper thresholds were applied in addition to adaptive thresholds based on biologically reasonable values (Grones et al., 2024; Luecken & Theis, 2019). This included an upper bound of 2% in nuclear libraries or 5% in protoplast libraries for organellar fractions.

## Doublet detection

Potential doublets were identified using SOLO (Bernstein et al., 2020) and Scrublet (Wolock et al., 2019). SOLO was applied using a library-specific scVI model trained on 2000 consensus HVGs (see below), whereas Scrublet was applied to raw counts across all genes using the Scanpy implementation, with 30 principal components, a simulated doublet ratio of 2 and an expected doublet rate of 0.06. Doublet thresholds were determined from the decision boundary of a two-component Gaussian mixture fitted to the respective score distribution. Only cells classified as doublets by both methods were excluded from downstream analyses.

## Data integration and visualization

*Medicago* and *Arabidopsis* single-cell and single-nucleus libraries passing QC were integrated across modalities separately for each species using SysVI (Hrovatin et al., 2025) in scvi-tools 1.5.0 (Gayoso et al., 2022). Highly variable features were identified using a consensus-based approach (see below). Counts were normalized to 10,000 counts per cell and log1p-transformed before SysVI training. Modality was included as the batch variable, while mitochondrial-, chloroplast-, ribosomal- and spliced-fractions were supplied as continuous covariates. Both models were configured with a ten-dimensional laten space, 128 hidden variables and a dropout rate of 0.2. Remaining variables were set to their defaults. Models were trained for a maximum of 200 epochs with early stopping enabled.

For visualization, neighbourhood graphs were constructed within the trained SysVI latent space using cosine as the distance metric. The number of neighbours was scaled to the dataset (k= √n) where *n* is the total number of cells and nuclei in the dataset. A two-dimensional UMAP (McInnes et al., 2018) was generated using random seed 42 and a minimum distance of 0.0 and 0.3 for *Medicago* and *Arabidopsis* respectively.

## Consensus HVG selection

Highly variable genes (HVGs) were selected using a consensus-based approach (Zhao et al., 2025). Input consistented of ambient RNA corrected counts. Genes detected in fewer than 10 cells were removed prior to ranking. Where library-size normalised counts were required as input, we used the Scanpy implementation (V1.12.3; Wolf et al., 2018) to normalize to 10^4^ counts per cell and log-normalized the counts. The following methods were implemented:

1. mean normalised expression;
2. the residual of variance above a LOWESS mean–variance trend on normalised counts (span 0.5);
3. the residual of variance above a quadratic mean–variance fit on log-normalised counts;
4. the Seurat v3 standardised variance on raw counts (Stuart et al., 2019);
5. Seurat normalised dispersion on log-normalised counts (Satija et al., 2015);
6. Cell Ranger normalised dispersion on log-normalised counts;
7. per-gene Poisson deviance from a constant-rate model;
8. per-gene negative-binomial deviance from a constant-mean model, with dispersion estimated by the method of moments.

Methods 4-6 used Scanpy implementations (Wolf et al., 2018). The consensus rank of a gene was the median of its rank across methods. Only genes ranked by every method were considered. Ties were broken by mean rank, followed by gene identifier. The top 2000 consensus-ranked genes were used for model training.

## Orthology-based annotation and label propagation Marker identification and reference annotation

Candidate marker genes for the input dataset were determined using a combination of cluster-independent and cluster-dependent approaches. Cluster-independent approaches included Hotspot (DeTomaso & Yosef, 2021), LMD (Li et al., 2025) and CFMF (Yin & Liu, 2025). The latter two were ported to Python, ensuring numerical equivalence with the original authors’ implementation. Cluster-dependent markers were identified using COSG (Dai et al., 2022), Wilcoxon rank-sum tests and t-tests as implemented in SCANPY (Wolf et al., 2018). Marker selection was performed on the full retained gene expression matrix (gene detection in at least 10 cells/nuclei).

Annotation of cell types was done using an orthology-based approach, essentially as described previously (Chau et al., 2025), with modifications. We first generated orthogroups containing tomato (*Solanum lycopersicum*), soybean (*Glycine max*), *Arabidopsis*, maize (*Zea mays*), rice (*Oryza sativa*), *Lotus japonicus* and *Medicago* using OrthoFinder V2.5.5 with default settings (Emms & Kelly, 2019). Root cell type markers for each of the integrated reference species were retrieved from the plant scRNAdb (D. Zheng et al., 2026). For *Lotus*, which is not part of the plant scRNAdb, we computed markers as described previously (D. Zheng et al., 2026) based on published wild-type data (Frank et al., 2023). Each reference marker and candidate marker gene was mapped to its corresponding orthogroup, enabling comparison of marker sets across species. Significance of overlap between reference and target marker sets was evaluated using a one-sided Fisher’s exact test, followed by Benjamini-Hochberg correction, as described previously (Chau et al., 2025). *q-values* < 0.05 were considered significant. Reference cell type calls were subsequently evaluated for consistency (across marker methods) and grouped or excluded when support was insufficient.

## Selection of seed cells

Annotated marker gene sets were scored in individual cells using the score_genes function as implemented in SCANPY (Wolf et al., 2018). Scores were standardized across cells for each gene set. Within each marker identification approach, multiple gene sets associated with the same cell identity were consolidated by retaining the highest standardised score per cell. The highest-scoring identity was subsequently selected as the candidate annotation for each cell. For each identity, a seed cell was defined as a cell meeting both of the following criteria:

1. Its score was non-negative and exceeded the second-best by at least 0.25
2. Its Score was at or above the 90th percentile of the corresponding population

This thresholding was applied separately to each gene set. Seeds from different marker identification approaches were consolidated through a majority vote rule. Tied assignments were dropped from the downstream annotation propagation pipeline. Cell identities with fewer than ten seed cells were also excluded from downstream label propagation.

## Semi-supervised label propagation

Seeded cell identities were propagated throughout the dataset using SCANVI (C. Xu et al., 2021) as implemented in scVI-tools 1.5.0 (Gayoso et al., 2022). The SCANVI model was trained for 100 epochs using the curated seed annotations and 100 labelled cells per class per epoch. A predicted cell identity was retained when the highest probability class score was at least 0.8. To prevent spurious annotations of outliers, we computed for each seed population the identity centroid within the SCANVI latent space. A cell whose Euclidean distance to the centroid exceeded 1.25 times the 95^th^ percentile of the seed-cell distance for that identity was annotated as ‘unassigned’. Final annotations were transferred to the original SysVI space and used for visualization and downstream comparisons.

## Cross-modal identity comparison and sequencing requirements

Cell identity was evaluated by marker discrimation using 25 training and 25 held-out cells per identity. An eligible cell identity had to be present in both modalities with sufficient cell counts: Cortex and Procambium for *Medicago* and Cortex, Endodermis and Atrichoblasts for *Arabidopsis*. Corrected counts were subsampled without replacement to 1,500 and 750 UMIs per cell, respectively, scaled to 10,000 counts and log1p-transformed. Top 50 positive markers were selected by Wilcoxon rank-sum testing, restricting the selection to genes detected in at least 10% of target identity cells.

Marker performance was evaluated using held-out one-versus-rest AUROC (area under the receiver operating characteristic curve, where 0.5 indicates chance-level performance and 1 indicates perfect discrimination), taking the median across genes and mean across classes. Programme AUROC used mean marker-panel expression. Results were averaged over three Medicago or 20 Arabidopsis splits. Markers were evaluated within their library, between same-modality libraries and across modalities. Cross-modality comparisons were treatment-matched in Medicago and included all nine nuclear–protoplast pairs in Arabidopsis.

Cross-library neighbour agreement was evaluated in each species’ joint SysVI (see **Data integration**) embedding using cosine distance and 20 nearest neighbours from the other library. Ten draws of up to 500 labelled cells per library were sampled without replacement. Same-label neighbour fractions were corrected by subtracting the mean from 20 target-label permutations. Pooled agreement was weighted by cell number across types represented by at least 20 cells in both libraries and summarised by the median across draws.

Cell-type pseudobulk comparisons used identities with ≥ 20 depth-eligible cells in both libraries. Cell numbers were matched per identity between libraries, capped at 200, over ten draws. Corrected counts were subsampled to 1,500 UMIs per cell in Medicago and 500 in Arabidopsis, summed by identity and transformed to log(CPM + 1). Genes required at least 10 pooled counts in each library, with at least 2,000 genes retained per comparison. Within each library, each gene was centred across the included cell types. Cross-library cell type expression profiles were compared using Spearman correlations. A match was considered reciprocal when each profile was the other’s highest-correlating cell type. To quantify how clearly the correct identity was distinguished, we subtracted the highest non-matching cell type correlation from the corresponding cell type correlation. Comparisons between libraries within modality as well as shuffled cell type labels were used as benchmarks.

Sequencing requirements were assessed by subsampling paired reads to 5%, 10%, 25%, 50% and 75% using seqtk (V1.5), followed by remapping and ambient correction as described above. Full-depth libraries were used as the 100% endpoint. Training and test cells were fixed across fractions, while markers were reselected at each depth using the procedure described above. Read requirements at AUROC 0.70 were interpolated linearly against log_₁₀_ read depth.

## Comparison of nod-factor responses

To generate a reference NF-responsive gene signature, we treated five-day-old *Medicago truncatula* cv. Jemalong A17 seedlings with 10□□ M *Sinorhizobium meliloti* Nod factors or an equivalent concentration of DMSO for three hours. The root susceptible zone was subsequently harvested and RNA extracted using the E.Z.N.A. Plant RNA Kit (Omega Bio-tek). Libraries were sequenced on an MGISEQ 2000 platform with paired-end 100-basepair reads. Reads were quantified using Kallisto v0.48.0 against the MtrunA17r5.0-ANR reference with annotation v1.9. Gene-level counts were imported using tximport v1.30 and analysed using DESeq2 v1.42.0, comparing NF-treated A17 samples with their corresponding mock controls. The resulting NF-induced reference comprised 311 genes.

NF-responses were then assessed relative to this three-hour A17 bulk signature, using 903 cells per library at 1500 UMIs over ten technical draws. Root hairs were excluded from the primary comparison due to their absence in the protoplast-based libraries. Pseudobulk responses were defined as:

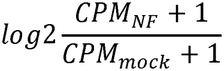

Eligible genes had ≥ 10 counts summed across NF and mock within each modality. Genes affected by either dissociation procedure were excluded from the analyses. Recovery of bulk-induced genes was determined through Mann-Whitney tests on AUROC scores.

## Reference-free analysis

To compare NF-responses independently of a bulk-defined signature we split cells from each NF and mock library into four groups. Groups one and two were used to identify genes consistently induced by NF-treatment in either modality, defining induced as a Log2FoldChange > 1 and at least five counts in both selection groups. Genes were ranked by the smaller of the two Log2FoldChanges. Dissociation-affected genes were excluded from analyses. Overlap between nuclear and protoplast gene sets was expressed relative to the expected overlap given the gene set size and common gene background. The expected overlap was defined as:

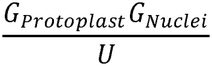

where *U* is the common gene background. The total overlap (*G_Protoplast_ ∩ G_Nuclei_*) was divided by this ratio. Values greater than one indicate greater overlap than expected by chance. For genes selected in both modalities we additionally computed agreement in NF-responses using the held-out groups three and four. Spearman correlations of NF-versus-mock log2 fold changes were calculated between nuclear group three and protoplast group four, and between nuclear group four and protoplast group three, then averaged. Correlations required at least ten shared genes.

## Results

### Protoplast and nuclear preparations induce a shared stress response

One of the principal motivations for snRNA-seq in plants is that nuclei can be isolated without prolonged enzymatic digestion of the cell wall. We therefore first asked to what extent protoplast and nuclei extractions induce a dissociation-associated transcriptional stress response. Through bulk comparisons with intact root tissues, we identified 3562 (|LFC| ≥ 1, *q* < 0.01) dissociation-responsive genes, representing ∼12% of the *Medicago* root transcriptome, during protoplasting. This was comparable to the protoplasting response in *Arabidopsis*, where 2453 genes, or 11.9% of the root transcriptome, were differentially expressed. By comparison, nuclei extraction in *Medicago* affected the expression of 1184 genes (|LFC| ≥ 1, *q* < 0.01), approximately one third of the number observed following protoplasting. Of these, 522 (434 induced, 88 repressed) were shared between the two preparations (Figure 2A-B, Suppl. Table S1).

**Figure 2.**
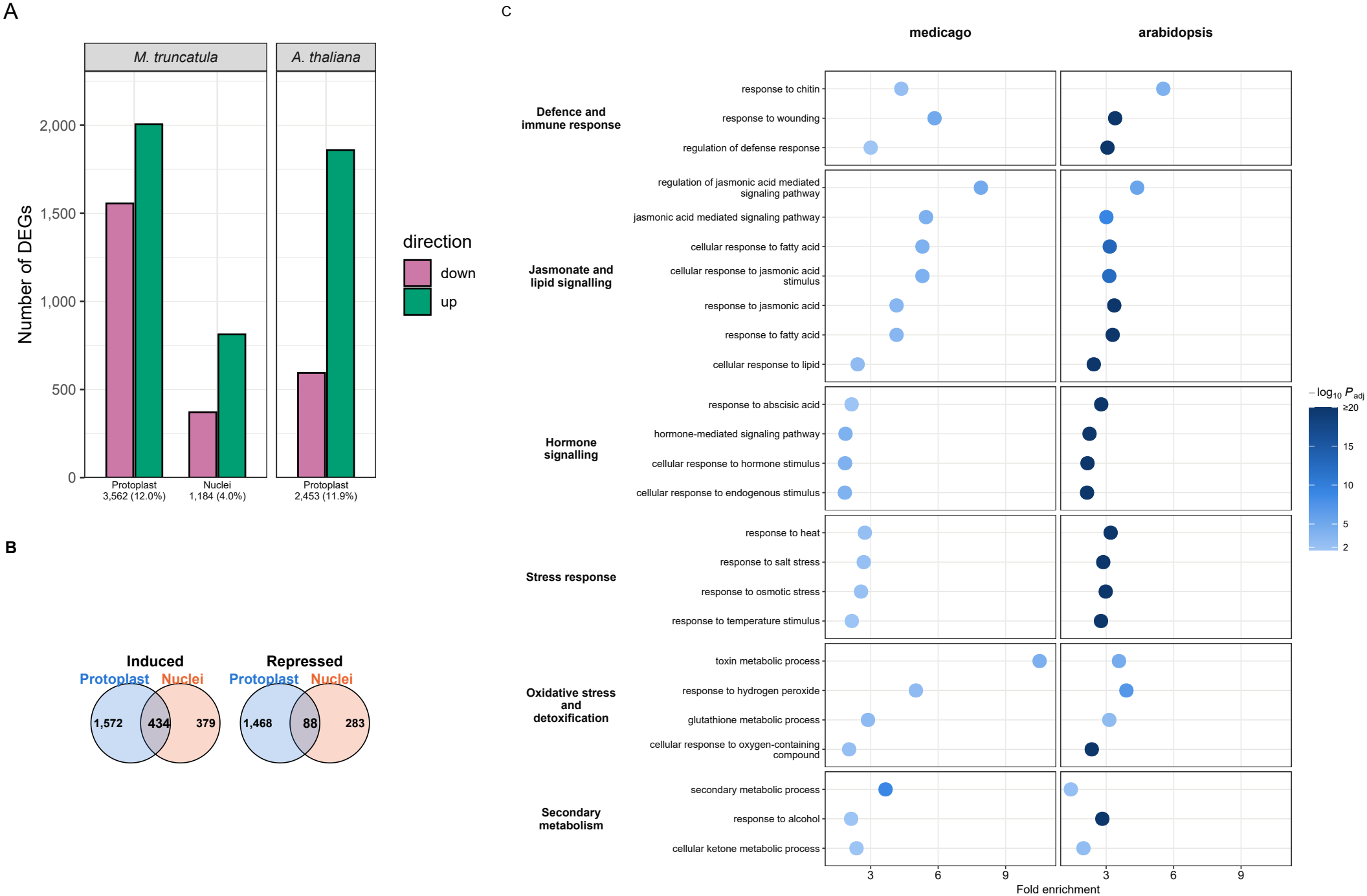
Protoplasting and nuclei isolation induce a shared stress response. A) Number of differentially expressed genes relative to whole tissue in Medicago (n = 3) and Arabidopsis (Denyer et al., 2019, n = 2). Genes are called at |log_2_ FC| > 1 and q < 0.01. B) Overlap between nuclei and protoplasting affected genes. C) Biological process enriched GO-terms across Arabidopsis and Medicago (q value < 0.05).

Gene Ontology (GO) enrichment of this shared gene set revealed a transcriptional response associated with tissue disruption and defence. Enriched terms included response to wounding, defence response, ethylene- and jasmonate-mediated signalling, response to salicylic acid, and flavonoid biosynthesis (Suppl. Table S2). A similar response was observed following protoplasting in *Arabidopsis*. Across biological-process-associated GO terms testable in both species, enrichment profiles were positively correlated (Spearman ρ = 0.77), with significant overlap between enriched terms (OR = 3.4, *p* = 4.6 × 10^-5^). In total, 27 GO terms were enriched among protoplasting-induced genes in both species including response to wounding, response to chitin, jasmonate-mediated signalling, response to hydrogen peroxide and glutathione metabolism (Figure 2C, Suppl. Table S2).

Thus, although the transcriptional changes associated with nuclei isolation were substantially smaller than those associated with protoplasting, neither preparation is transcriptionally neutral. Both are associated with a shared stress programme related to tissue disruption and defence. While the protoplasting response was considerably broader, the nuclei extraction also induced a nuclei-specific dissociation response. Moreover, the similarity between *Medicago* and *Arabidopsis* indicates that major components of this response are conserved across species.

## Nuclear preparations show inconsistent cell recovery

We next asked how consistently each modality produced datasets suitable for downstream analyses. Across the Medicago experiments, we generated 14 nuclear libraries using various iterations of the isolation protocol. Of these, 11 failed to yield workable data. Only the three FANS-sorted libraries retained 2368–3195 nuclei of sufficient quality for downstream analyses (Suppl. Table S3). *Arabidopsis* appeared similarly inconsistent: a reanalysis of five FANS-processed nuclear root tip libraries (Farmer et al., 2021) retained three libraries passing our quality control (QC) pipeline (922, 1697 and 3776 cells respectively). Even among those QC-passed libraries we note substantial differences in QC-metrics and cell recovery (Suppl. Table S3). By contrast, all comparable 10x protoplast libraries passed the implemented QC-thresholds.

## Nuclear recovery is limited at multiple stages of processing

To determine where nuclear recovery was lost, we followed reads through the progressive stages of mapping, background correction, UMI deduplication, and cell filtering. Low-yield libraries consistently mapped 86.8% (75.2–91.7) of input reads across both species, overlapping the 88.1% (80.2–91.6) observed in retained FANS nuclear libraries. Poor mapping therefore did not explain the loss of nuclear profiles (Figure 3, Suppl. Figure S3, Suppl. Table S3). Instead, unsuccessful libraries displayed a variety of failure conditions.

**Figure 3.**
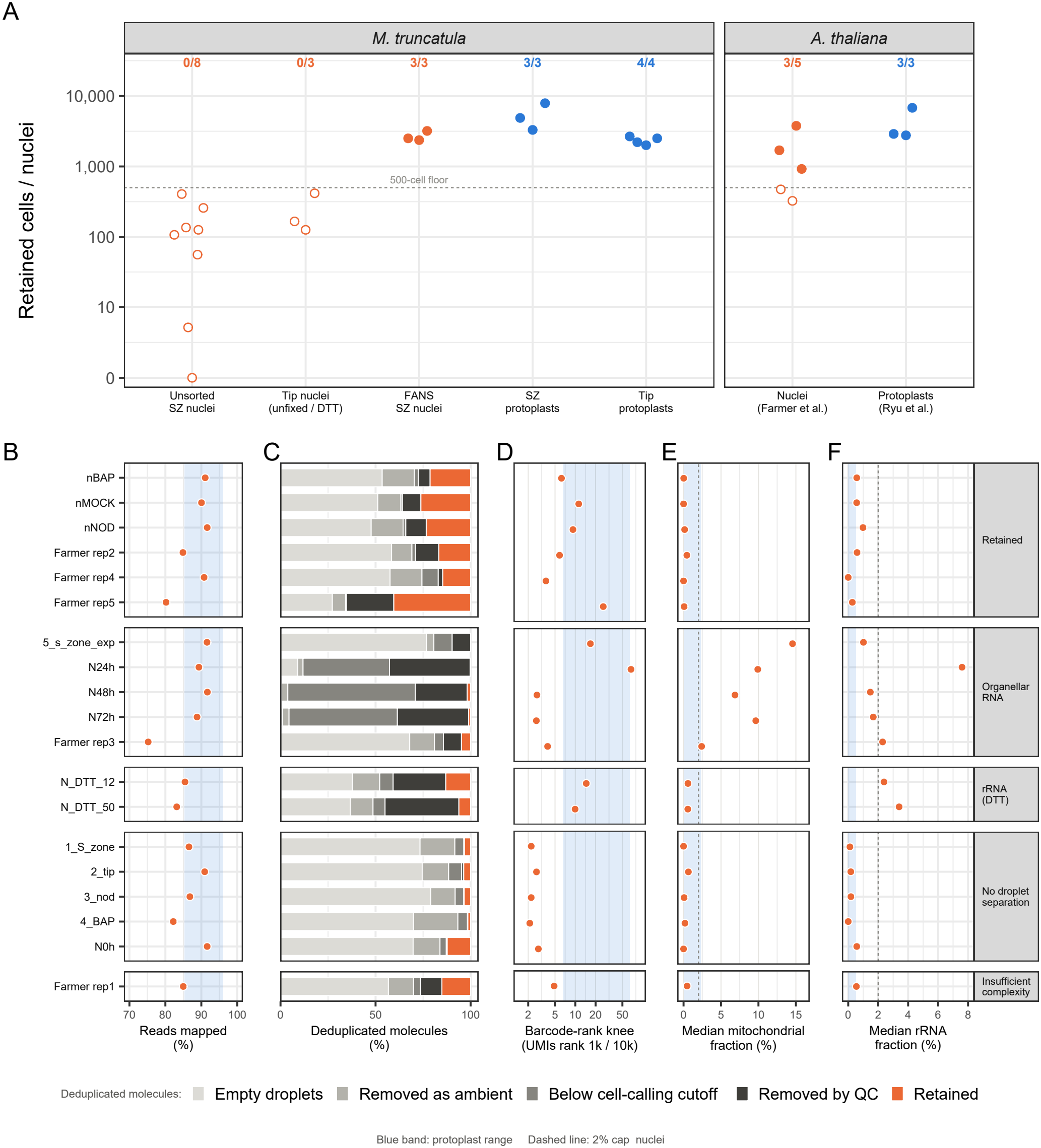
Nuclei preps are inconsistent. A) Retained cells per library, filled points pass the lower bound of 500 cells per library. B) Read mapping statistics per library. C) Deduplicated molecule fate. D) Barcode-rank sharpness (rank 1000 divided by rank 10000). E-F) Median mitochondrial and ribosomal rRNA fractions. Dashed lines mark the 2% cutoff used in nuclei quality control. Across B-F, the blue band represents the protoplast range

Several libraries, primarily preparations not subjected to FANS, displayed a loss of single-cell behaviour, characterized by linearly degrading barcode-rank curves (Suppl. Figure S1) and a failure to identify putative droplets from “empty” background. Other nuclear preparations passed the lower bound of initial barcode-rank-based putative droplet identification but would subsequently lose putative nuclei through adaptive quality control and absolute organelle-based filters. In two of these libraries the barcode-rank curve lacked a clear knee, indicating that these barcodes cleared the minimum count threshold rather than being separated from the empty-droplet background (Figure 3D, Suppl. Figure S1). Failed libraries were further characterised by elevated organellar RNA fractions, with median mitochondrial fractions of 8.7% (2.4–14.6) compared with 0.12% (0.00–0.44) in the retained FANS nuclear preparations. Although nuclear libraries were subjected to stricter absolute organellar thresholds, the elevated mitochondrial fractions also distinguished these unsuccessful preparations from retained nuclei processed using the same filtering strategy (Figure 3E, Suppl. Figure S2).

Fixation attempts using a dithiobis(succinimidyl propionate) (DSP) based protocol revealed a third failure mode, retaining ribosomal-RNA fractions of 2.89% (2.39–3.40), thereby surpassing the 2% threshold and leading to a loss of individual nuclei (Figure 3F). Together, these findings indicate that low nuclear yield does not arise from a single processing bottleneck. Instead, attrition occurred both during initial separation of putative nuclei from the background and during subsequent filtering of profiles with elevated organellar or ribosomal RNA. These patterns suggest that sample purity is a major determinant of successful nuclear recovery.

## Nuclear libraries recover fewer informative UMIs per input read

Having examined where nuclei are lost during processing, we next focussed on the libraries retained for downstream analyses and asked how efficiently sequencing reads were converted into informative counts. We define informative as the fraction of reads converted into UMI counts after ambient RNA removal, deduplication and QC. The fraction of reads retained as informative was 4.71% (4.45–5.03) for *Medicago* nuclei compared with 12.02% (10.23–14.62) for matching protoplast libraries. A similar trend was observed for *Arabidopsis*, where nuclear libraries recovered 2.81% (0.61–6.57) of input reads as informative compared to 39.51% (36.34–41.90) in protoplasts (Figure 4A, Suppl. Table S3). Depth correcting to an equal number of reads per cell revealed a similar trend. Recovered nuclei yielded 2.0-fold (1.2–2.6) fewer informative UMIs per read in *Medicago* and 10.6-fold (5.2–20.4) fewer in *Arabidopsis*.

**Figure 4.**
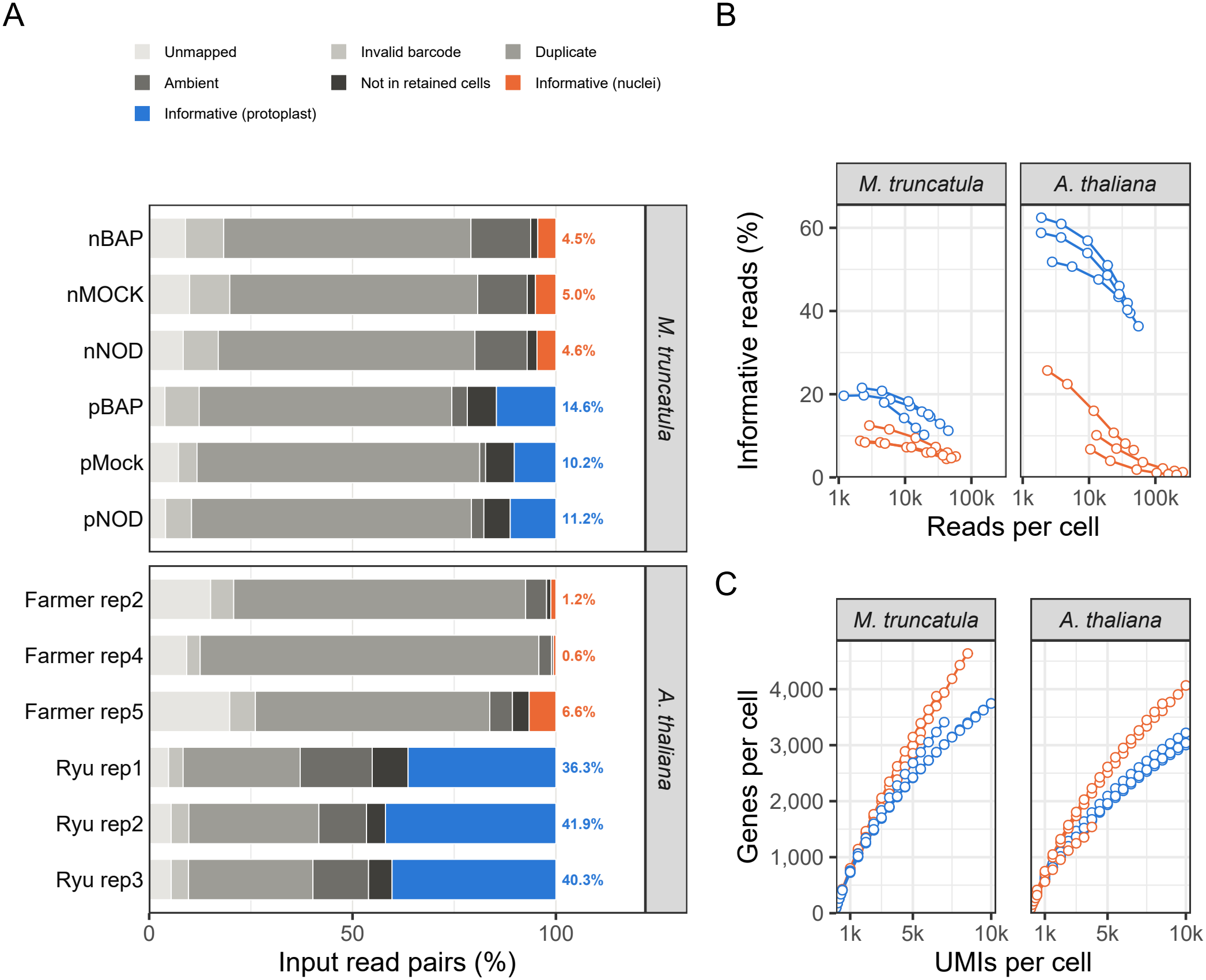
Nuclei convert reads to informative unique molecular identifiers (UMIs) at reduced efficiency. A) Fate of input read pairs per library. Informative UMIs are defined as ambient-removed (CellBender), deduplicated and in QC-passed cells. B) Informative yield across a range of subsampled read depths. C) Genes detected per cell at fixed UMI depths.

Although the nuclei UMI yield was reduced, this did not correspond to a loss in gene detection capabilities. Downsampling protoplasts and nuclei to a common equal depth of 1500 UMIs per cell (qualifying 62.3% (53.0–71.3) of nuclei and 64.1% (51.3–72.2) of protoplasts) detected a mean of 1112 (1069–1144) genes in nuclei compared to 1027 (1001–1063) in protoplasts (Figure 4B-C, Suppl. Figure S4). Similarly in *Arabidopsis*, down sampling to a common depth of 500 UMIs (which every retained nucleus or cell reached in all libraries), captured 372 (322–414) genes per cell in nuclei versus 359 (350–375) in protoplasts (Figure 4B-C, Suppl. Figure S4). Thus, nuclear libraries converted fewer input reads into retained UMIs, but at matched UMI depth, those UMIs sampled a comparable, if not slightly broader, range of genes.

## Cellular compositions are modality dependent

The two modalities recovered markedly different distributions of annotated cell populations (Figure 5, Suppl. Table S4). In the *Medicago* datasets, pericycle cells represented approximately 2.1% (1.5–2.6) of retained nuclei, compared to 37.9% (33.1–41.6) of retained protoplasts. Conversely, root hair and endodermal populations were almost entirely absent in protoplast libraries (0.15% (0.10–0.18) and 0.50% (0.08–1.00)) while the nuclei did retain these cells (23.9% (13.7–36.7) and 13.9% (13.2–15.2) respectively). Similar modality-dependent shifts were observed in *Arabidopsis* libraries such as the lateral root cap cells (0.0–0.1% in nuclei versus 22.5% (15.7–32.9) in protoplasts) (Figure 5A). Other cell-type proportions similarly varied between modalities. Nuclei and protoplasts thus recover different cellular representations of the sampled tissue. However, these proportions reflect the combined effects of physical isolation and expression-based annotation and will thus heavily depend on the user’s dissociation protocol and annotation methodology. Nonetheless, the substantial differences in recovered cell-type composition indicate that modality choice influences the biological populations represented in downstream analyses.

**Figure 5.**
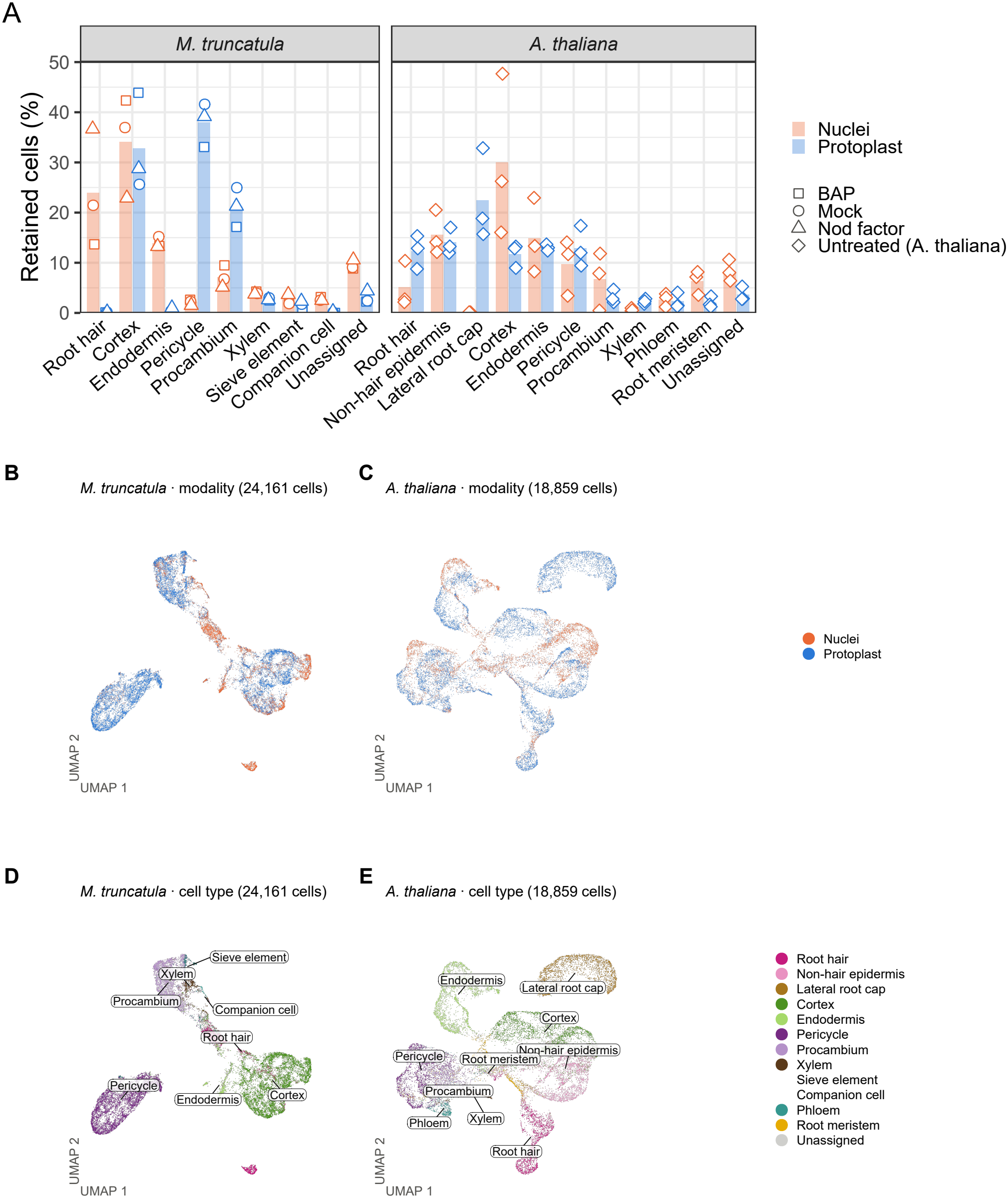
Cell-type composition is modality dependent. A) Library share of identified cell types per modality. Points show individual libraries, while shapes represent treatments. B-E) UMAP visualisations of each species integrated across modalities. Cells are coloured by modality (B-C) or cell type (D-E).

## Cell identity is represented by modality-specific transcriptional signals

Noting the differences in cellular composition, we next characterized how well each modality covered shared cell-type populations. To this end we compared library-derived marker discrimination and performance. In *Medicago*, within-library marker performance was comparable, though marginally elevated for the nuclear modality. Mean held-out marker AUROC was 0.785 (0.782–0.788) in nuclei and 0.720 (0.705–0.734) in protoplasts (Figure 6). *In Arabidopsis* we observed the reverse trend, with greater variability between libraries, attaining nuclear AUROCs of 0.634 (0.617–0.661) compared to 0.682 (0.667–0.691) for protoplasts (Figure 6C). Successful nuclear libraries thus discriminate cell identity equally well, with the modality differences depending on the species and/or dataset.

**Figure 6.**
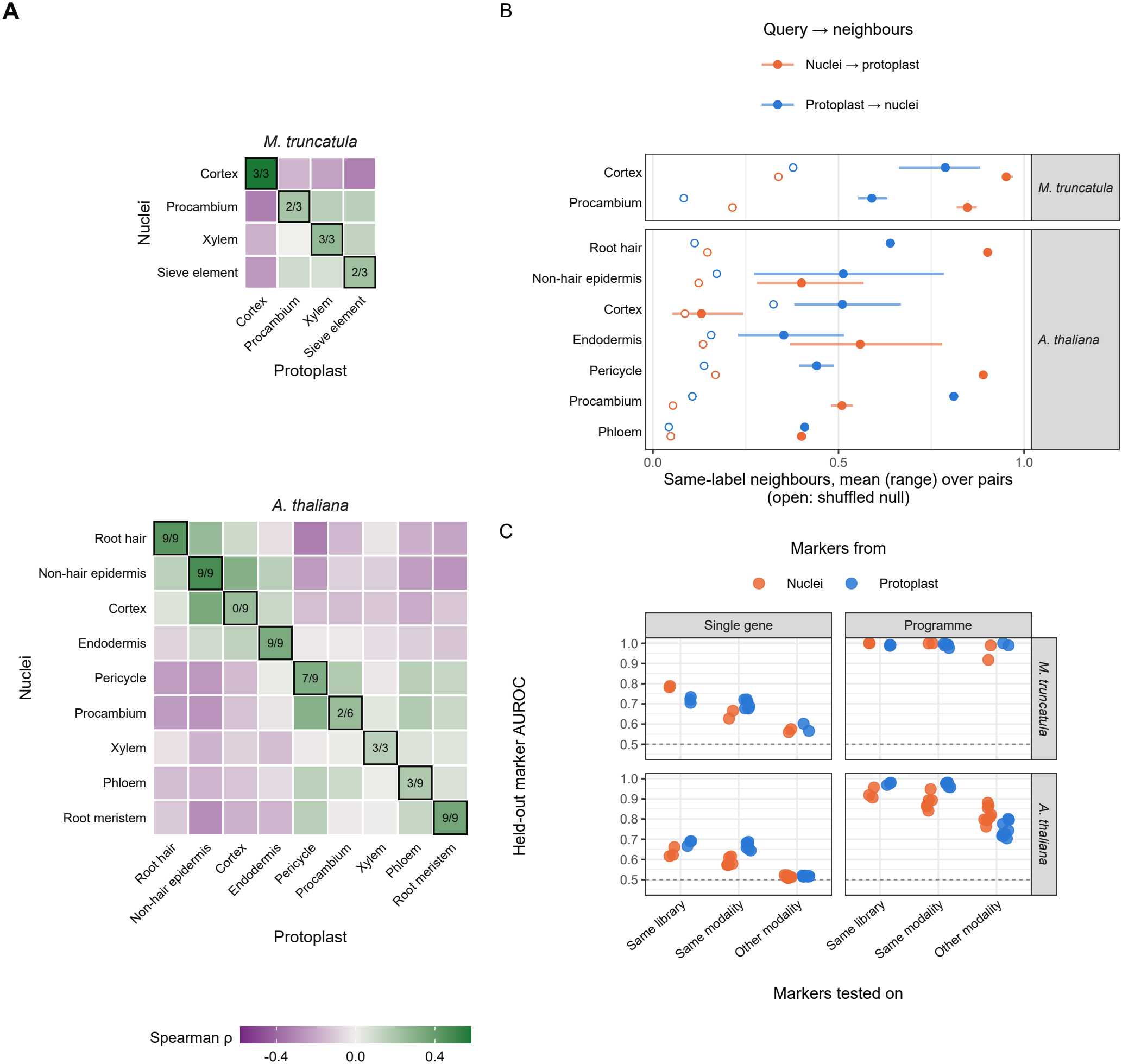
Cell identity is encoded by modality specific genes. A) Correspondence of cell type expression profiles across modalities (Spearman ρ). Top: Medicago mean over the three treatment pairs, Bottom: Arabidopsis averaged across replicates. Diagonal marks same cell-type pairs. Numbers indicate number of library pairs in which cell type was matched. B) Neighbourhood agreement per cell type. Values represent fraction of nearest neighbours sharing the same cell-type label in the other modality. Open points represent chance expectation; points show the mean over library pairs and bars the range. C) Held-out marker performance across and within modalities. Programmes (aggregates of 50 markers) outperform individual genes.

We next asked how these identities corresponded across modalities at two levels. At the population level, we compared the average expression profile (centroid) of each cell type between modalities. At the level of individual cells, we asked whether a cell’s nearest cross-modal neighbour carried the same identity label. Measures were compared relative to a label-shuffled null (representing chance matches) and the same statistic between two replicates of the same modality.

Cell identity was recovered above chance at every comparison. Cross-modal centroid analyses matched corresponding cell types for all five shared types in the Medicago mock and BAP pairs, two of five in the NF pair, and 5–7 of the 7–9 shared types across the Arabidopsis pairs (Figure 6A, Suppl. Table S5, Suppl. Figure S5). Neighbourhood agreement ranged from 0.55 to 0.976 across Medicago cell types and directions depending on cell type and direction (Figure 6B, Suppl. Figure S6), while in *Arabidopsis* it ranged from 0.37–0.78 / 0.23–0.51 in nuclei-to-protoplast and protoplast-to-nuclei respectively (Figure 6B). However, these values were consistently lower than the between-replicate agreement. Relative to this comparison, centroid margins reached 0.33 (−0.01–0.52) and nearest-neighbour agreement 0.87 (0.80–0.93) in Medicago. In Arabidopsis, they reached 0.27 (0.23–0.34) and 0.42 (0.27–0.60). Both modalities therefore recover the same cell identities, but the expression profiles that define those identities differ, both in cell-type averages and in individual cells.

However, although cell identities were conserved across modalities, the individual genes differed substantially between modalities. Cross-modality marker transfer was near chance (AUROC 0.576 (0.560–0.602) / 0.516 (0.508–0.523)) across *Medicago* and *Arabidopsis* respectively (Figure 6C). We do note that between-library, within-modality, marker transfer also reduced AUROC scores in *Medicago*, ranging from 0.627–0.722 compared to the within-library scores of 0.746 (0.705–0.788), though this is at least partially confounded with a treatment effect. *Arabidopsis* retained cross-library marker discriminability within modalities; 0.665 (0.644–0.687) for protoplasts compared to 0.587 (0.573–0.615) for nuclei (Figure 6C). The discrepancy in individual marker performance did not imply a loss of the underlying cell-identity programme. When combining markers into transcriptional programmes, cross-modality cell identification scores remained high, reaching AUROC values of 0.974 (0.918–1.000) in *Medicago* and 0.783 (0.704–0.881) in *Arabidopsis* (Figure 6C). Cell identity is thus conserved across modalities at the level of transcriptional programmes, yet individual drivers of identity are strongly modality dependent.

## Sequencing depth differentially affects transcript recovery from Medicago and Arabidopsis nuclei

Considering the earlier identified reduced read-to-information efficiency of nuclei, we next asked how many extra sequencing reads a nuclear library required to reach comparable levels of cell-identity discrimination. We subsampled libraries, reprocessed them and tested marker discrimination using the same training and test cells at each fraction (Figure 7). We compared the reads per cell at which each library first reached an AUROC of 0.70, a level reached by every library except *Arabidopsis* nuclear replicate 2. The NF *Medicago* pair could not be assessed, due to too few cells per cell type for this design.

**Figure 7.**
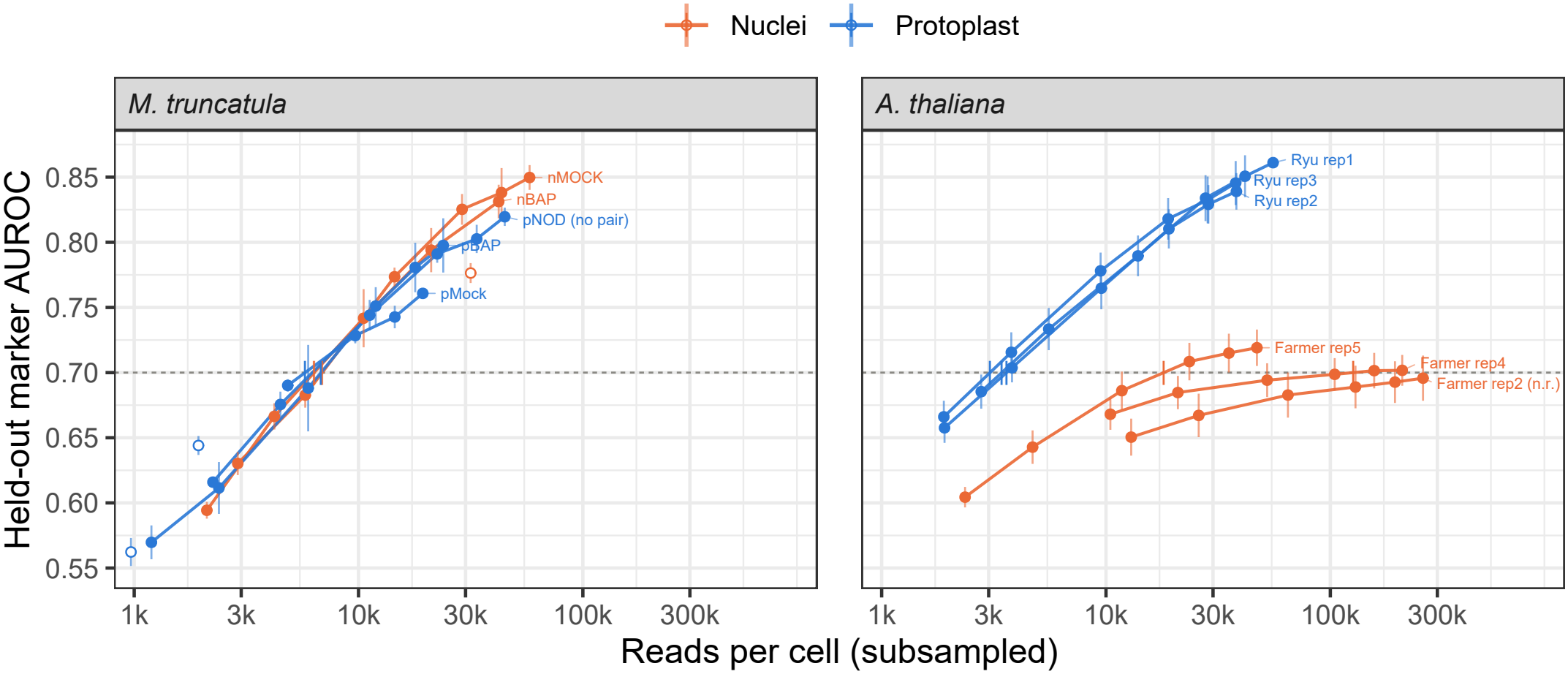
Sequencing depth differentially affects transcript recovery from Medicago and Arabidopsis nuclei. Held-out marker AUROC after subsampling each library to 5–75% of its reads. The same cells and markers were used across comparisons. The dashed line marks the AUROC 0.70 target; labels name each library at full depth (n.r., never reaches 0.70; no pair, nNOD not assessable). Error bars represent standard deviations across technical splits.

Setting an absolute requirement of AUROC 0.70, *Medicago* nuclei required little to no extra sequencing, reaching an AUROC of 0.70 at 1.19 times as many reads per cell as protoplasts under mock conditions, and 0.93x under BAP treatment (Figure 7, Suppl. Table S6). *Arabidopsis,* however, required a much larger sequencing investment: replicate five required 5.4 (5.0–5.9) and replicate four 37.9 (35.1–41.6) times as many reads per cell as the three protoplast replicates to reach an AUROC of 0.70, while replicate two never reached 0.70 (maximum 0.696). Replicates two and four were-already sequenced near saturation (0.91 and 0.95 respectively), levelling off near AUROC 0.70 at 210,000–260,000 reads per cell. The protoplast libraries by comparison reached AUROCs of 0.84-0.86 at saturation levels of 31-35%. In these nuclear libraries performance was therefore limited by library complexity, and additional sequencing investments would not lead to better cell type discriminations.

## Biological responses are conserved at the programme level, but diverge at the gene level

Differences in recovered cell-type compositions do not necessarily indicate how well either modality is able to capture a biologically meaningful transcriptional response. We therefore used the early transcriptional response to rhizobial Nod factors as a model biological response to benchmark response recovery. This allowed us to assess not only whether both modalities recover a common biological response, but also whether they agree on the individual genes and effect sizes underlying that response. We compared the single-cell NOD-minus-mock contrasts with the three-hour bulk NF response (**methods**). To minimize the effects of cell count and sequencing depth, we used matched cell and UMI budgets (903 cells, 1500 UMIs per cell) testing each modality on the genes it detects, with dissociation-responsive genes removed. Root hairs were excluded from the initial comparison due to their poor representation in the protoplast libraries.

Both nuclei and protoplasts recovered the induced component of the NF-response, though the response was more strongly recovered in nuclei (155 versus 78 testable of the 311 bulk-induced genes) reaching AUROC scores of 0.859 versus 0.782 in protoplasts (Figure 8). Directional agreement across the responsive genes was similarly higher in nuclei, 86.6% compared to 72.7% in protoplasts. The root hair population did contribute substantially to the response; reintroducing it raised nuclear AUROC to 0.964 and directional agreement increased from 86.6% to 96.6% (Figure 8A). Noting the much larger nascent RNA fraction in nuclei, we tested whether this explained the stronger NF-signal. After decomposing into spliced and unspliced counts, nuclei retained high AUROC in both layers (0.838 and 0.823) while protoplast unspliced AUROC was substantially lower (0.617 versus 0.764). The nuclear advantage was thus not solely driven by a greater unspliced transcript abundance (Suppl. Figure S7).

**Figure 8.**
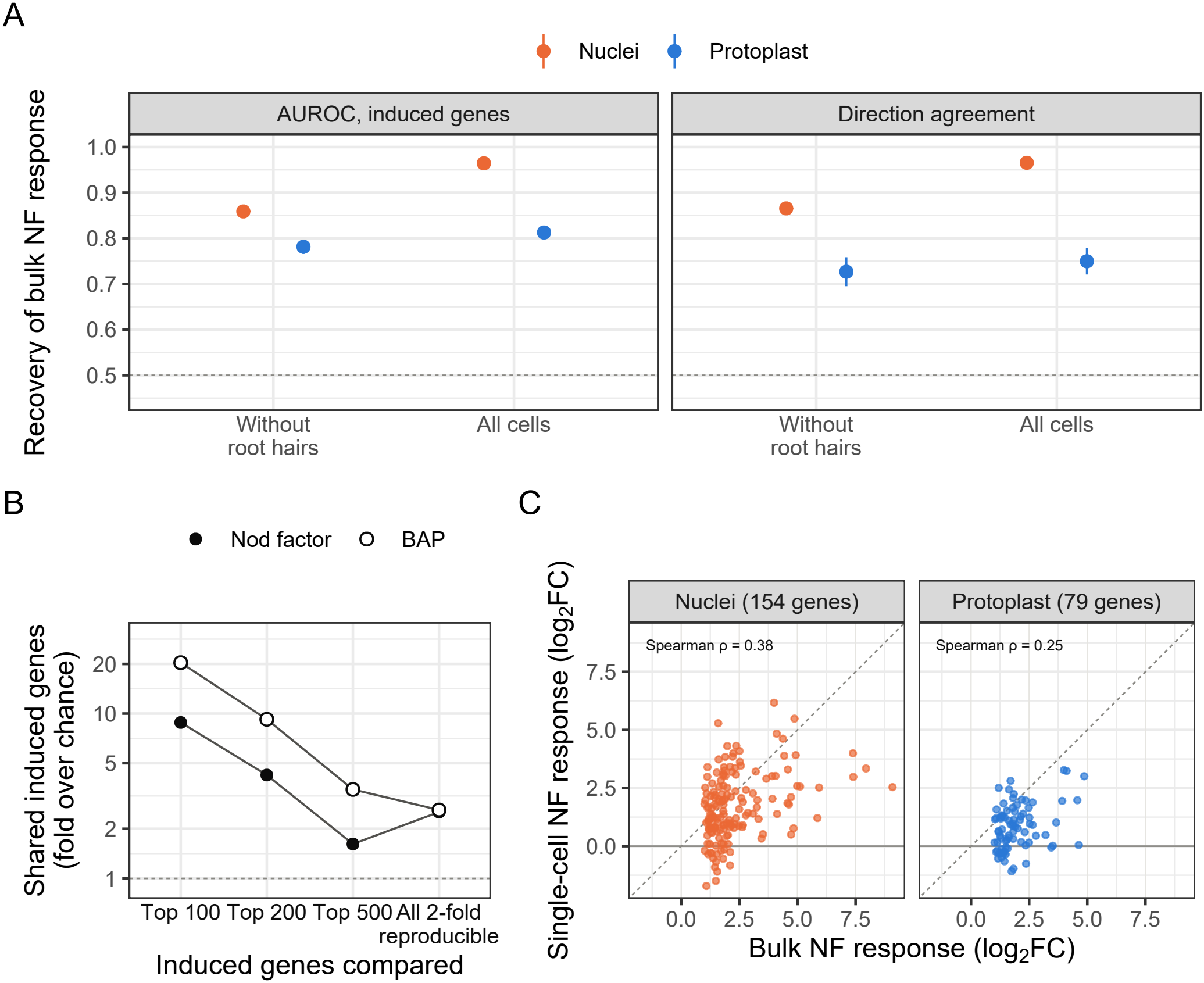
Modalities capture similar biology at the programme level. A) AUROC and directional agreement of nod factor-response genes in protoplast and nuclei datasets, either with or without root hairs. B) Reference-gene-set-free agreement between modalities. Genes induced in both, as fold over the overlap expected by chance, for the top 100, 200 and 500 induced genes. C) Per-gene single-cell Log2FC against bulk Log2FC.

Despite recovering a similar NF-programme, the individual genes induced differed substantially between modalities. Reference-free mock versus treatment contrasts (genes called NF responsive in each treatment versus mock contrast without the bulk reference) shared 4.4% of nuclear and 7.6% of protoplast-induced genes; this overlap was nonetheless 2.53-fold greater than expected by chance (Figure 8B). Agreement was strongest when considering the most responsive genes, with the top 100 induced genes overlapping 8.8-fold more often than expected randomly (Figure 8B). Even among the commonly called induced genes, their relative ranking correlated poorly across preparations (*Spearman* ρ = 0.26) substantially below within-modality reproducibility (Suppl. Figure S8). Consistent with earlier findings, the modalities appear to capture a similar core programme yet diverge substantially in individual gene contributions.

Despite the marginal advantage nuclei offer in programme recovery, neither modality quantitatively reproduced the bulk response at the level of individual fold changes. At matched UMI depth, the median induced response in nuclei was +1.56 versus +0.76 in protoplasts. Nevertheless, median gene-level disagreement with the bulk reference was similar between modalities at approximately 1.16 (1.14–1.17) log2 fold change. Similarly, induced gene rankings were poorly reproduced by the single-cell datasets across modalities; ρ = 0.376 for nuclei (0.637 when retaining root hairs) and ρ = 0.247 for protoplasts (Figure 8C). Thus, both modalities can capture a biological response, with stronger recovery by nuclei libraries partially driven by cell type composition. However, neither single-cell dataset quantitatively reproduced the bulk response. Single-cell profiles are therefore best interpreted as capturing the broad structure and directionality of transcriptional responses.

## Discussion and conclusion

Single-cell and single-nucleus RNA sequencing provide cellular resolution by profiling fundamentally different cellular compartments and relying on distinct isolation procedures. In plants, the isolation of intact cells requires enzymatic digestion of the cell wall to generate protoplasts, a process that can induce stress responses and potentially distort the transcriptional state. Single-nucleus RNA sequencing offers an alternative, by enabling comparatively rapid sample preparation through mechanical disruption rather than enzymatic digestion. This rapid isolation, combined with a more generalisable protocol across species and tissues, is considered an important advantage of snRNA-seq (K. Wang et al., 2023). However, our results show that the distinction between the modalities extends beyond preparation convenience: they differ in molecular recovery, cellular representation and gene-level signals, while preserving similar high level biological information. Our data reveal a common principle: provided a nuclear preparation succeeds (which in our hands was an exception), across cell identity and biological responses, modality-dependent biases strongly affect individual gene measurements, while the higher-order biological programmes are robust across datasets.

## Lower total RNA content in nuclei increases the importance of sample purity

Following transcription, RNA is quickly exported out of the nucleus into the cytoplasm. Consequently, snRNA-seq consistently captures fewer total RNA molecules per nucleus than whole-cells. Individual studies repeatedly report anywhere between 6- and 10-fold reductions relative to protoplasts (Farmer et al., 2021; Grones et al., 2024; Guillotin et al., 2023), in line with the trend in our findings and consistent with the animal field (Ding et al., 2020). This reduced molecular yield does not one-to-one translate into reduced gene recovery. At the dataset level, nuclei recover ∼90% of the genes detected in the corresponding cell datasets (Farmer et al., 2021; Guillotin et al., 2023). Our findings extend this to the level of individual nuclear profiles. Nuclei consistently convert fewer input reads into retained UMIs, but at matched UMI depth, this is not accompanied by a proportional loss in gene diversity.

The lower total RNA content of nuclei further increases the relative importance of sample purity. A given quantity of ambient contaminants will make up a proportionally larger share of each nuclear profile. Concordantly, we find contamination to be the main failure mode among our own and assessed external snRNA-seq libraries.

Such ambient contaminants primarily arise during the isolation procedure. Mechanical disruption releases cytoplasmic RNA into the suspension which, if not properly cleaned, creates an ambient pool that is co-encapsulated with the nuclei (Fleming et al., 2023; Yang et al., 2020; Young & Behjati, 2020). This ambient contamination can mask genuine cell-type-specific expression and produce spurious or misannotated populations (Caglayan et al., 2022). Additionally, mRNA and ribosomes can adhere to the outer nuclear surface and shed during further sample processing, adding a second source of ambient contamination (Arceneaux et al., 2023). Several bioinformatic tools have been developed to identify and remove ambient RNA (Fleming et al., 2023; Young & Behjati, 2020). However, such tools can only improve an already workable sample and will not recover a dataset contaminated to such an extent that individual cells can no longer be identified. FANS-based protocols thus seem to be a prerequisite for successful snRNA-seq.

However, FANS itself is not guaranteed to remove all ambient contaminants, as we still note mitochondrial contamination even in published FANS-based nuclei datasets (Cervantes-Pérez et al., 2022).

## Nuclei are complexity limited

Ambient RNA correction removed a median of 7.7% (5.7–11.5) of counts per nucleus in *Medicago,* compared with 0.8% (0.6–0.8) per protoplast. In *Arabidopsis* datasets the difference was smaller and less consistent (7.4% (4.9–9.9) versus 4.6% (3.2–6.8)). Ambient contamination can thus not be the sole cause of the relatively poor consistency of snRNA-seq library preparation. The nuclear inconsistency therefore also appears to reflect a general difficulty in recovering sufficient endogenous molecular complexity from the low-RNA count nucleus. The analysed *Arabidopsis* libraries show this directly. Current guidelines recommend sequencing to at least 50% saturation, finding diminishing returns beyond approximately one read per cell per gene (Grones et al., 2024; M. J. Zhang et al., 2020). Two out of three Arabidopsis libraries were sequenced to >90% saturation, at which point almost every additional read re-observes an already counted molecule. Yet they still differed substantially in UMIs recovered per nucleus. Such differences cannot be resolved by further sequencing, because complexity is set when each nucleus’s RNA is captured and reverse-transcribed in the droplet. It depends on how much RNA the nucleus retains and how efficiently it is converted into UMI-tagged cDNA (Islam et al., 2014). Processing time may be an additional factor, as RNA leaking from damaged nuclei would both lower per-nucleus complexity and enlarge the ambient RNA pool. Our data cannot separate this from low intrinsic nuclear RNA content. Unfortunately, complexity cannot be measured directly before sequencing. Assessment of nucleus integrity before loading and cDNA yield after amplification provide indirect proxies, with more reliable estimates resulting from shallow pilot sequencing experiments before full commitment (Daley & Smith, 2013; Grones et al., 2024).

Similar reasoning separates deeper sequencing from wider coverage. Profiling more nuclei can increase the total number of UMIs and range of biological states and/or identities sampled across the dataset, even when each individual nucleus remains shallow. In comparative *Arabidopsis* and *maize* datasets, Guillotin et al. report needing about twice the number of nuclei to resolve the same number of clusters as protoplasts (Guillotin et al., 2023). Increasing cell number can therefore partly compensate for low per-nucleus RNA content at the population level but cannot restore resolution within individual nuclei. A general pattern therein emerges. snRNA-seq can provide similarly broad transcriptome coverage as scRNA-seq, despite reduced molecular content. However, the limited endogenous RNA pool exaggerates the impact of ambient contaminants, thereby placing a much greater demand on preparation purity, which also requires extensive optimisation.

## Nuclei and protoplasts provide complementary views of the transcriptome

Neither modality is guaranteed to sample a tissue proportionally to its true cellular composition. Every preparation step acts as a filter; whether that filter constitutes a bias or enrichment depends on whether it was intended or not. Protoplasts are particularly sensitive to unequal representations due to their size and the requirement for enzymatic digestion. Cell walls differ in composition and thickness between cell types and across species. A particular enzyme mixture may readily release one group of cells, while failing to release another (Grones et al., 2024; Guillotin et al., 2023; Somssich et al., 2016). Other tissues are entirely recalcitrant to enzymatic digestion, such as the symbiosome-containing cells of the root nodule (Liu et al., 2023; Pereira et al., 2025; L. Wang et al., 2022).

An additional filter arises during cell capture. Plant cell size ranges anywhere from 10-80 µm (Grones et al., 2024). Single-cell platforms scale capture efficiency with cell size or outright reject cells beyond a certain diameter. 10x Genomics for instance officially supports cell diameters up to 30 µm (though the theoretical limit is 65 µm), while BD-Rhapsody reports reduced capture efficiency beyond 20 µm (upper limit unknown) (10x Genomics, n.d.; BD Biosciences, 2022; EPFL Gene Expression Core Facility, 2019; Grones et al., 2024). Larger cells can thus inadvertently be excluded or depleted, which may indirectly enrich smaller cells, such as meristematic populations (Grones et al., 2024; L. Wang et al., 2022).

Published datasets however also suggest that accessibility of a tissue to digestion shapes the captured population more than size alone. *Arabidopsis* root studies consistently report underrepresentation of stele tissues, while overrepresenting root hairs (Jean-Baptiste et al., 2019; Shulse et al., 2019). Such a pattern would run against a size filter but follows the order in which cells are released; outer tissues are exposed to the protoplasting mix first and inner tissue only after the outer layers have been released. Our *Medicago* datasets fit the same explanation but from the other end, generally showing enrichment of inner tissues relative to the nearly depleted root epidermis. The root epidermis may have not survived the longer incubation period (two hours versus one hour typical for *Arabidopsis* root protocols). In principle, digestion times could be used to shift the captured populations; however the longer cells spend protoplasting, the more likely they are to lose their transcriptional identity (H. Zhang et al., 2026).

Nuclei avoid the requirement for cell wall digestion and have consequently recovered populations poorly represented or absent in protoplast datasets (Farmer et al., 2021; Guillotin et al., 2023). However, nuclei are subject to their own filters. FANS separates nuclei by size and fluorescence intensity of the used DNA-stain (Sunaga-Franze et al., 2021; C. Zhang et al., 2005). Additionally, nucleus size scales with DNA content and ploidy. FANS-gate definition can therefore also alter which nuclear populations enter the final library (Bhosale et al., 2018; Jovtchev et al., 2006; Vinardell et al., 2003). Thus, nuclei remove one major source of bias, cell-wall digestion. Indeed, in animal tissues snRNA-seq is regarded as providing less biased cellular coverage with respect to digestion (Bakken et al., 2018). However, neither modality should be assumed to represent the true cellular composition. Atlases should therefore require external validation, whereas targeted experiments can deliberately exploit these biases to enrich cell types of interest.

## Modality choice influences the recovered transcriptional response

Beyond the cells they recover, the modalities also differ in the sampled RNA pool. The cellular transcriptome primarily samples the cytoplasmic RNA pool, which is presumed to reflect more stable transcript composition over time by integrating transcript production and degradation (Gaidatzis et al., 2015; Lefaudeux et al., 2022). The nuclear pool, however, is presumed to track changes in gene activity more rapidly (La Manno et al., 2018; Lacar et al., 2016). This time component strongly interacts with sample preparation time. Protoplast isolation requires prolonged enzymatic digestion during which transcription can continue. A transient response present at harvest (such as our NF-treatment) may thus decay, progress or be replaced by a dissociation-associated response during sample preparation. Inhibiting transcription during isolation, as is possible with actinomycin-D, can preserve some stress responses otherwise masked by dissociation (Leonhardt et al., 2004; Tenorio Berrío et al., 2025). However, actinomycin-D blocks new synthesis without halting decay, so short-lived transcripts may still be lost (Narsai et al., 2007; Tenorio Berrío et al., 2025). Nuclei are typically isolated within 30-60 minutes,with the procedure performed cold (Grones et al., 2024; Guillotin et al., 2023), and sample an RNA pool weighted towards recent transcription, making snRNA-seq potentially more suitable for resolving rapid, transient responses.

Sequencing the nuclear pool does, however, result in an uneven representation of gene activity. Part of this bias is technical. Aberrant poly-A priming in 3’ based capture protocols can bias the detection towards longer transcripts, by virtue of them containing more potential poly-A sites (Svoboda et al., 2022). This effect may be particularly pronounced for long intronic regions captured by snRNA-seq (Gorin & Pachter, 2023; Kuo et al., 2024). Nuclear transcript abundance is further shaped by biological transcript processing. Longer transcripts tend to reside in the nucleus longer before transport, while short, intron-less transcripts are exported through faster or alternative pathways (Coyle et al., 2011; Lee et al., 2020; Pavan et al., 2023). Intron-retention further complicates this relationship because retention is an actively regulated process, rather than merely representing incomplete processing (Ner-Gaon et al., 2004). Many retained-intron RNAs remain solely in the nucleus, until a splicing signal is received (Göhring et al., 2014; Kalyna et al., 2012), serving as reservoirs which can be rapidly post-transcriptionally spliced and exported in response to developmental or environmental signals, without requiring *de novo* transcription (Naro et al., 2017; Yue et al., 2020; Zhou et al., 2024). Splicing kinetics also vary substantially between genes depending on intron length, splice site strength, and the availability of splicing factors (Lefaudeux et al., 2022; Pai et al., 2017; Wachutka et al., 2019). As a result, the nuclear transcriptome represents a mixture of recent transcription, regulatory retention and capture artefacts. It is thus best interpreted as a record of recent activity, rather than a direct proxy for a cell’s transcriptional output.

## Transcriptional programmes are more robust than individual genes

Together, these modality-dependent differences predict that the measured importance of any individual gene reflects modality as well as biology. Our identified markers exemplify this point. Within libraries both modalities discriminate cell identity, yet the individually selected markers rarely transfer. A gene identified in nuclear data is favoured based on transcription rate, transcript length and nuclear retention, while a marker in protoplasts is favoured by stability. There is thus no reason to expect these to coincide fully. Cell identity itself was, however, not lost. Combining markers into transcriptional programmes recovered cell identities across modalities. In the plant root datasets examined here, cell identity was thus differentially encoded between modalities at the level of individual genes but consistently recovered at the programme level.

Related observations in mammalian systems suggest that this pattern is not unique to plants. In animal datasets drawn from both single-cell and single-nucleus technologies, individual marker genes captured cell types imperfectly, but aggregating 10 to 200 markers gave near-optimal performance (AUROC > 0.9) in annotation across datasets and modalities (Fischer & Gillis, 2021). We suspect this increased performance to be a consequence of aggregation diluting gene- and modality-specific technical biases. Transcript length, nuclear retention, stability and dropout effects differ from gene to gene, such that their individual effects partially cancel out across a programme, while the biological signal accumulates (Crow et al., 2018; Holland et al., 2020). Our *Medicago* NF-response comparisons suggest this same principle extends beyond cell identity. Higher-order transcriptional programmes should be more transferable between modalities than the precise quantitative contribution of any single gene.

These observations suggest a distinction between qualitative and quantitative interpretation of single-cell data. Quantitative measures such as gene abundance, fold changes or cell-type proportions are shaped by sample-specific parameters such as the sampled RNA compartment. By comparison, broader qualitative features such as cell identity, programme activity and response direction were more stable across modalities. Comparisons across samples and modalities are therefore more defensible at a qualitative level. This does not, however, mean that individual genes are unimportant. A gene’s statistical ranking within a dataset does not equate to its biological relevance, which depends on the biological context, experimental design and the question being addressed (Pullin & McCarthy, 2024; Squair et al., 2021).

## Practical implications for experimental design

Taken together, our comparative analyses of plant root datasets indicate that the relative advantage of protoplast and nuclear profiling depends on the biological question being asked; neither modality should be treated as universally superior for single-cell experiments. Where a robust protoplasting protocol is available, scRNA-seq can offer greater preparation reliability and molecular yield. Nuclei, in contrast, may be preferable for difficult-to-isolate tissues or for experiments in which preservation of a transcriptionally transient, timed response is critical. These advantages come at the cost of molecular yield and a greater dependence on sample purity. Comparing across modalities, analyses at the level of transcriptional programmes and relative patterns were considerably more robust than any individual gene-level measurements. Modality choice should thus be guided by the biological properties that must be preserved, rather than by assuming either offers a more faithful view of the transcriptome.

When feasible, a paired experimental design would simultaneously leverage the unique strengths of each modality. Genes and programmes that hold up in both modalities are more likely to reflect biology than technique, while differences may themselves reflect differences in response timing, RNA processing or transcript stability. The value of paired profiling therefore lies in both corroborating shared signals and in revealing complementary aspects of the biological response.

## Author contributions

Conceptualisation, KA, RH, WK; methodology, KA, SM, AvS; data generation, SM, AvS, data analyses, KA; software, KA; visualization, KA; writing initial draft, KA; review and editing, KA, RH, WK; writing final version; KA, RH, WK; supervision, RH, WK; funding acquisition, WK. All authors read and approved the final manuscript.

### Supporting information

Supplementary Figures S1–S8 are provided in the accompanying combined figure PDF. Their legends are included at the end of this document.

## Funding

This research is funded by the Dutch Research Council (NWO); NWO-VENI (863.15.010) and NWO-VIDI (VI.Vidi.193.119) to W.K., and Graduate School “Experimental Plant Sciences”.

## Conflicts of interests

The authors declare no competing interest.

## Data and code availability

Raw and processed sequencing information generated in this study has been deposited at the Gene Expression Omnibus under accession number GSE355924. The single-cell and single-nucleus RNA-seq processing suite of tools, including read mapping, quality control, annotation, and integration, is available at https://github.com/kelvinadema/scPlantTools. Manuscript-specific analysis scripts and notebooks, including figure-generation scripts, are available at https://github.com/kelvinadema/plant-scrna-vs-snrna.

## Disclosure of generative-AI usage

Generative artificial intelligence (genAI) was used during preparation of this Manuscript. Analysis code was largely implemented with the help of genAI models from either Anthropic (Claude Opus 5, 5.1/Fable 5, 5.1) or OpenAI (ChatGPT sol/luna 5.6 and GPT-6 Astra) following design decisions and methodological choices made by the authors. Manuscript text was drafted by the K.A. with the assistance of genAI, where genAI usage mainly consisted of textual edits, structural reorganisations and literature fetching. Literature fetching involved Claude Opus 5.5 connected through the Zotero MCP with a custom paper-search-mcp tool (https://github.com/openags/paper-search-mcp). All genAI-assisted text, code and literature suggestions were reviewed by the authors. We retain sole responsibility for the contents of this manuscript.

---

**Supplementary Table S1.** Differentially expressed genes after protoplasting or nuclei extraction relative to intact tissue.

**Supplementary Table S2.** Gene Ontology enrichment results of dissociation responsive genes.

**Supplementary Table S3.** Quality control metrics and cell recovery of nuclear and protoplast libraries.

**Supplementary Table S4.** Cell type compositions of retained cells per library.

**Supplementary Table S5.** Cross-modal correspondence of cell type centroids.

**Supplementary Table S6.** Sequencing read budget for cell identity discrimination.

## Notes

### Competing Interest Statement

The authors have declared no competing interest.

