## Supplemental figures S1-S8 for "Modality choice shapes biological information recovery in plant single-cell and single-nucleus transcriptomics"

**A**

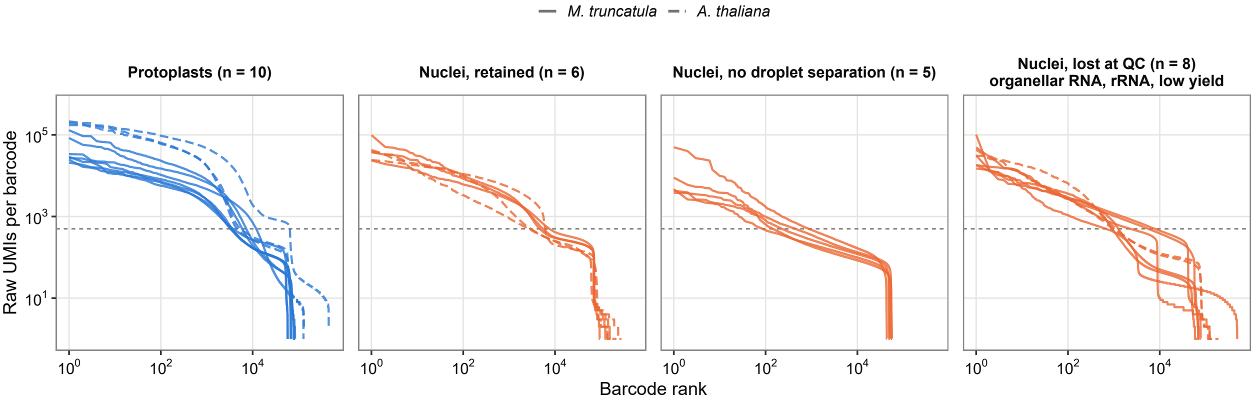



**B**

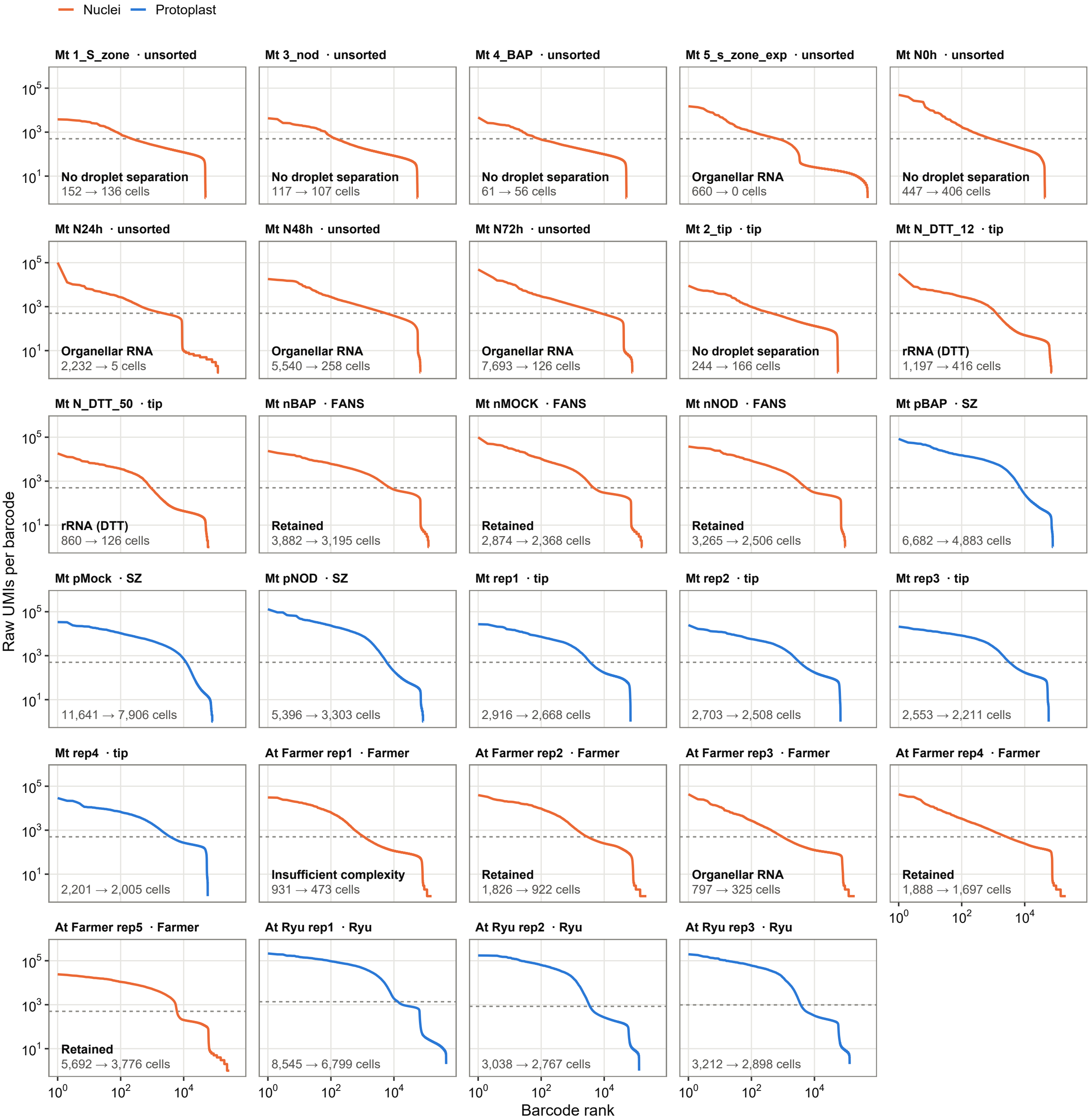



Supplementary Figure S1. Barcode-rank curves of all libraries. Raw UMIs per barcode against barcode rank on a log scale A) All libraries overlaid, grouped by outcome: protoplasts, retained nuclei, nuclei without clear droplet separation, and nuclei lost at QC. Solid lines, Medicago; dashed lines, Arabidopsis. B) Barcode rank curve per library. The dashed line marks the count threshold used to call candidate cells; numbers give candidate barcodes and the number of retained cells alongside the failure mode of each nuclear library. Supports Figure 3.

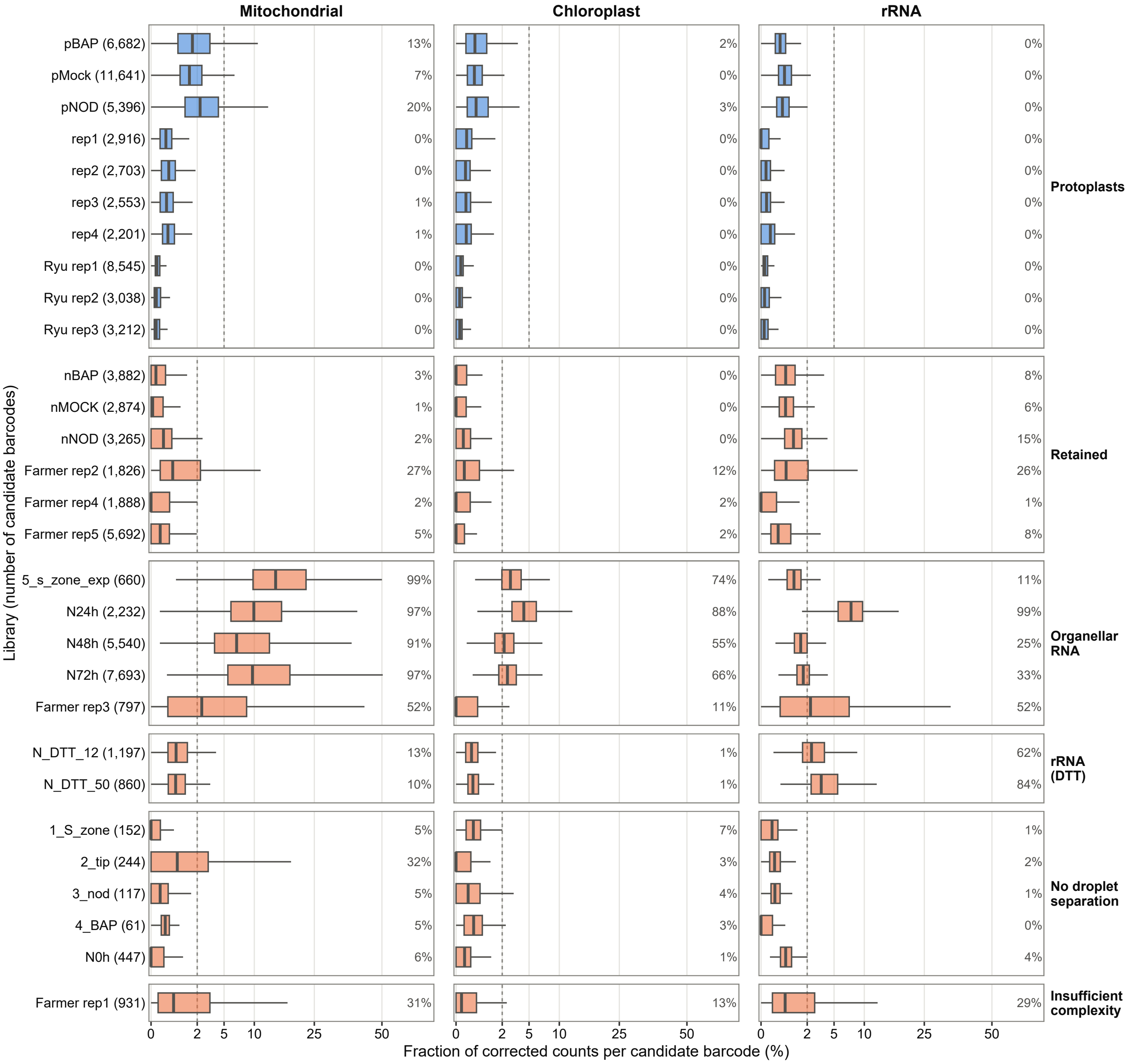


Supplementary Figure S2. Organellar and ribosomal RNA content of nuclei and protoplasts. Per-barcode mitochondrial, chloroplast and rRNA fractions (of ambient RNA corrected counts) for every putative cell/nucleus before adaptive QC. Libraries are grouped by failure mode (as in Figure 3B–F). Dashed lines mark the absolute caps applied (2% for nuclei, 5% for protoplasts); numbers on the right give the share of candidates above the threshold. Boxes show the median and interquartile range, whiskers 1.5 × IQR; x axis square-root scaled. Supports Figure 3.

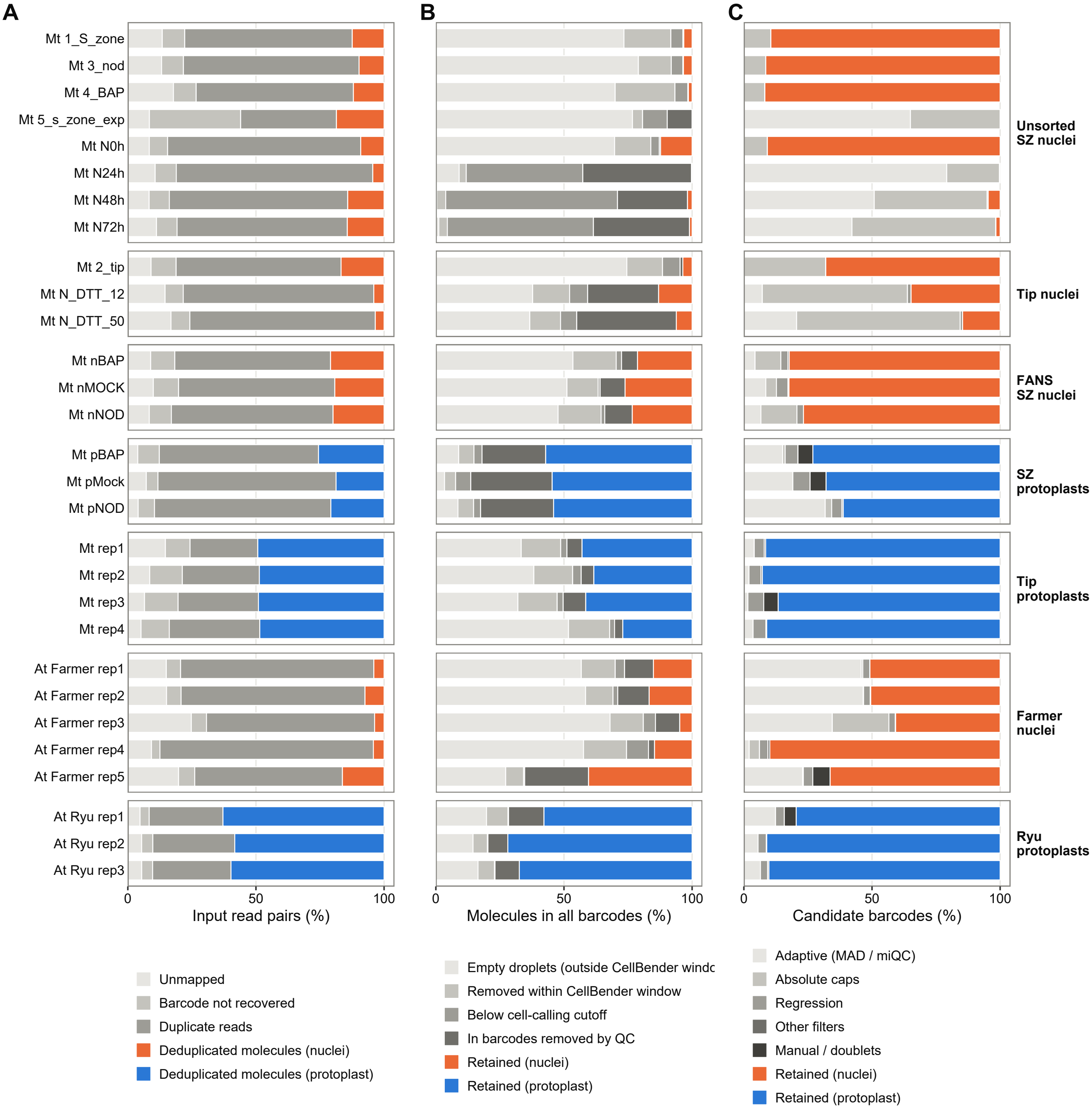



Supplementary Figure S3. Read and molecule flow of every library. One row per library, grouped by preparation as in Figure 3A. A) Fate of input read pairs: unmapped, lost to barcode correction, duplicate reads, and the deduplicated molecules (UMIs) they collapse to. B) Fate of deduplicated molecules, removed as ambient, in barcodes below the cell-calling cutoff, in barcodes later removed by QC, or retained. Outside ambient model refers to empty droplets. C) Putative droplets and their progression through the QC pipeline. Losses are grey; retained fractions are coloured by modality. Supports Figure 3.

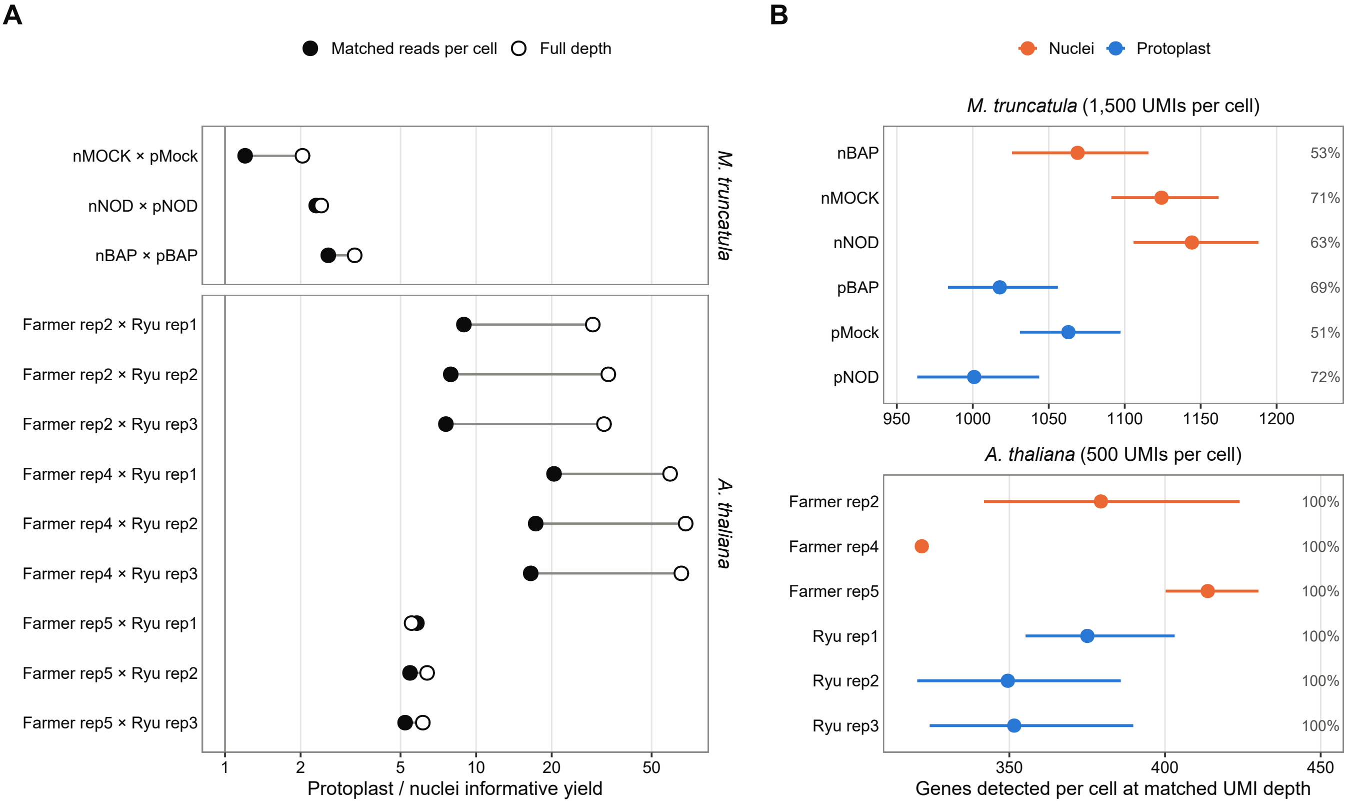


Supplementary Figure S4. Informative yield and gene detection at matched depth. A) Ratio of protoplast to nuclear informative yield for each nucleus × protoplast pair, at matched reads per cell (filled) and at full depth (open). A ratio of 1 means equal yield; values above 1 mean the protoplast library converts reads into informative UMIs more efficiently. B) Genes detected per cell after downsampling every cell to the same number of corrected UMIs (Medicago 1,500; Arabidopsis 500). Points show the mean over cells and bars the interquartile range of per-cell means over 5 draws. Numbers reflect the percentage of cells reaching the matched depth. Supports Figure 4.

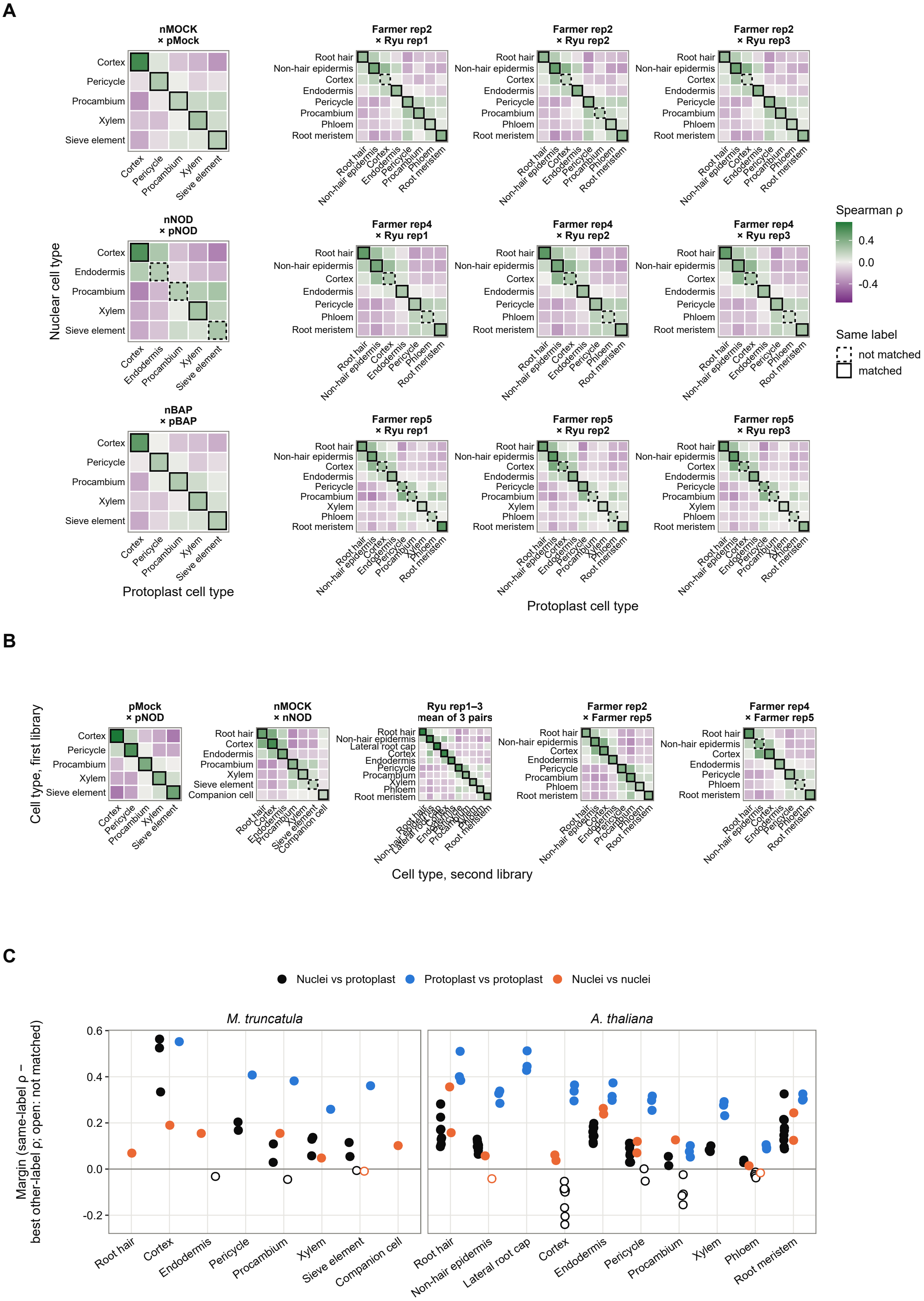


Supplementary Figure S5. Cell-type centroid correspondence across and within modalities. Spearman ρ between the centroid of every cell type in one library (rows) and every cell type in another (columns), median over 10 draws. Outlined diagonal cells mark same-label pairs: solid, matched (reciprocal best match in ≥ 50% of draws and above the label-shuffled null); dashed, not matched. A) Across modalities: Medicago nMOCK × pMock, nNOD × pNOD and nBAP × pBAP; Arabidopsis all nine Farmer rep2/4/5 × Ryu rep1–3 pairs. B) Within modality: Medicago protoplasts and nuclei across treatments; Arabidopsis protoplast replicates (mean of the three pairs) and nuclear replicates. C) Margin per cell type (same-label ρ minus the best other-label ρ) for every pair in A and B; open points, not matched. Supports Figure 6.

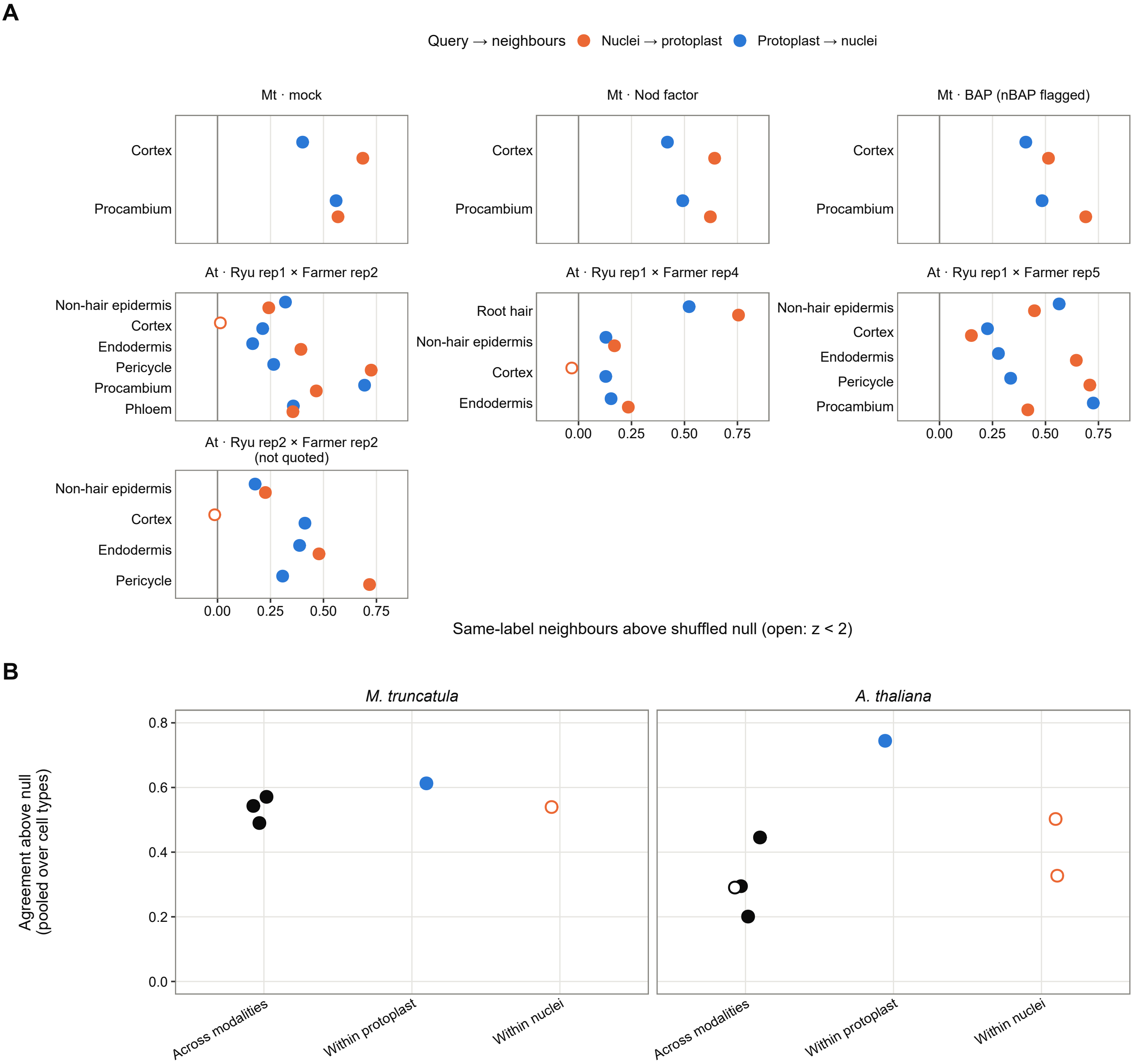



Supplementary Figure S6. Cross-modal k-nearest-neighbour label agreement. A) Fraction of a cell's 20 nearest neighbours from the other library that share its identity, minus the label-shuffled null. Only cell types with ≥ 20 cells on both sides are shown. B) Agreement above the null pooled over cell types, across modalities and within each modality. Supports Figure 6.

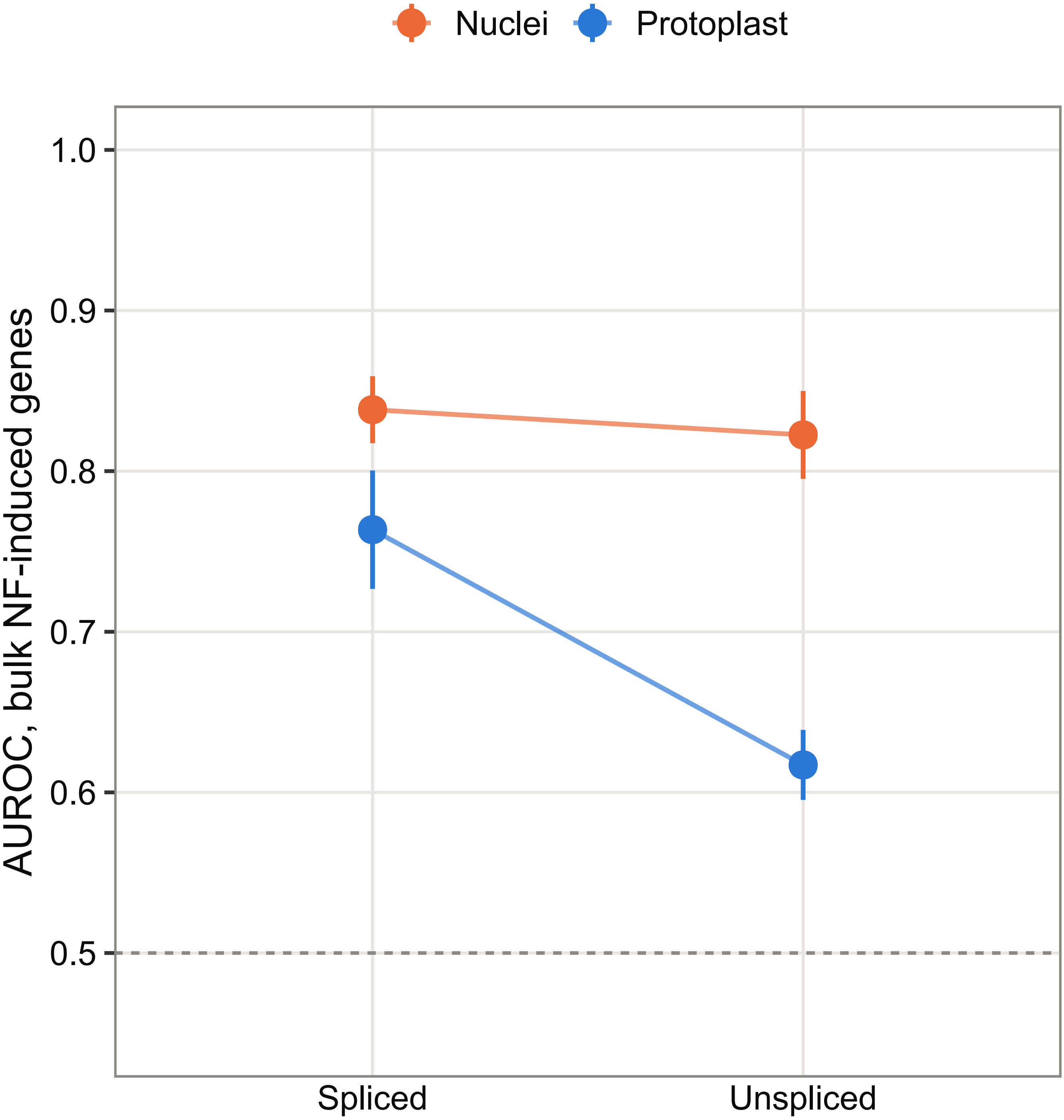


Supplementary Figure S7. Nuclear NF response does not depend on unspliced RNA. AUROC of the bulk NF-induced genes (3HPA), ranked by single-cell NF-versus-mock log2 fold change against all other genes, computed separately on spliced and unspliced counts. Error bars, SD over 10 draws; dashed line, chance (AUROC 0.5). Supports Figure 8.

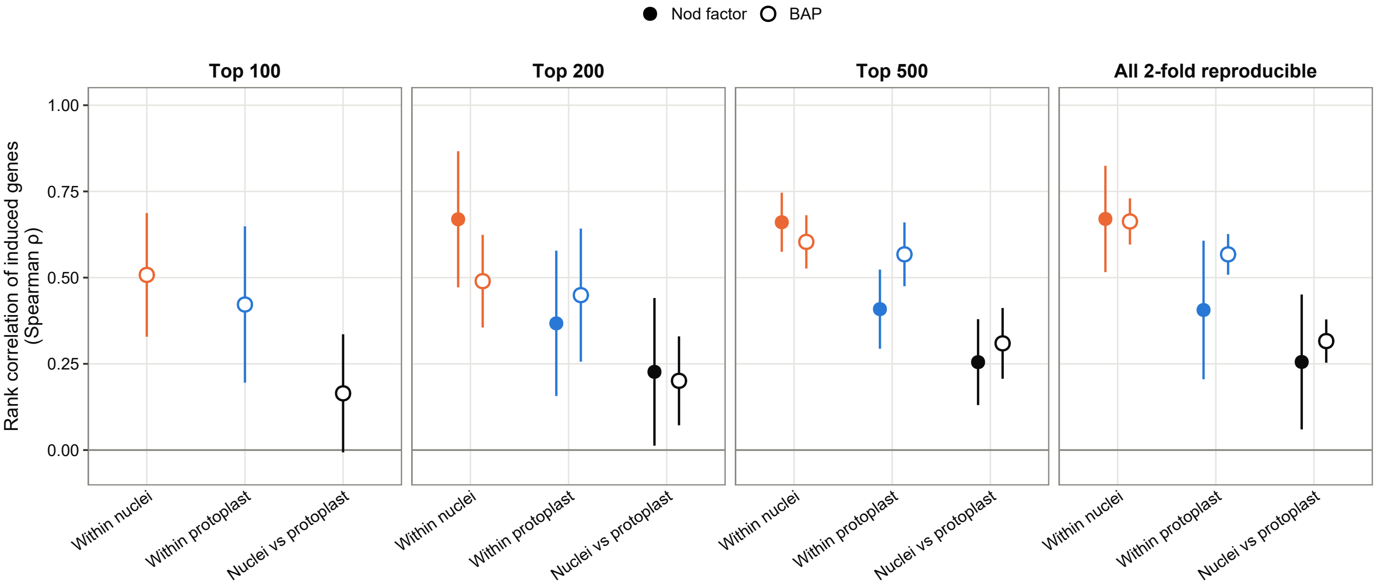


Supplementary Figure S8. Gene rankings of the treatment response reproduce within, but not across, modalities. Spearman $\rho$ between the log2 fold change ranks of genes induced in both modalities (NF or BAP versus mock; without root hairs; dissociation-responsive genes removed). Panels show the top 100, 200 and 500 induced genes and all two-fold reproducible calls. Points, mean over 10 draws; bars, SD. Filled, NF; open, BAP. NF top 100 is omitted (too few shared genes in 9 of 10 draws). Supports Figure 8.
